# How much genetic gain is lost by rounding optimum contributions to whole matings? A one-generation upper bound for breeding programs of different size

**DOI:** 10.64898/2026.12.03.770843

**Authors:** Eduardo Salazar-Treviño, José Emmanuel Gómez-Rocha

## Abstract

Optimum contribution selection (OCS) is usually sequential: continuous contributions are optimized, turned into whole numbers of matings, usually by rounding, and mates allocated. We bounded the genetic gain this step can lose, for one generation with additive merit, a group-coancestry budget and limits on matings per animal. Gain and group coancestry depend only on how many matings each animal receives, so no plan in whole matings can exceed continuous OCS with the same constraints, and the difference from a final plan bounds the loss. On a pig line, two simulated populations and a multi-generation benchmark, with 150 to 1 000 matings and six budgets, the bound was at most 0.75% of gain whichever way the plan met the budget. With 30 matings the bound for the rounded plan, repaired by single moves, reached 6.85% on the benchmark and 9.91% on the pig line, and a local search lowered these to 6.47% and 7.68%. The bound grew with the share of the budget taken by the coancestry floor, the lowest group coancestry the number of matings allows. On sets of 25 sires and 75 dams, simulated or real, the integer problem was solved to tolerance in 437 of 539 cases, the rest at the three tightest budgets; where solved, local-search plans were within 0.62% of its optimum. Final plans should be checked by recomputing group coancestry: in the published GOCSMA pipeline, mate allocation changes how often each parent is used, and the final plan exceeded the budget at the published setting.

## 1 Introduction

Optimum contribution selection (OCS) (Meuwissen, 1997; Woolliams et al., 2015) is the standard way to balance expected genetic gain against the loss of genetic diversity in a breeding program. It chooses the genetic contributions of the candidates to the next generation so that their expected merit is maximal while their group coancestry stays below a bound. With continuous contributions the problem is convex and is solved routinely, for example by interior-point, semidefinite or second-order cone methods (Pong-Wong and Woolliams, 2007; Yamashita et al., 2018).

A breeding program has to turn contributions into matings. The usual practice is sequential: the continuous contributions are turned into whole numbers of matings or offspring per animal, by rounding (e.g. Grundy et al., 1998), by dropping small contributions and rescaling the rest, or by judgment, and a mate-allocation step then decides who is mated to whom, commonly by minimizing the average coancestry of the mated pairs (Sonesson and Meuwissen, 2000). Software built around the continuous problem, such as optiSel (Wellmann, 2019), follows this order, and applied studies likewise optimize contributions and leave the matings to a later step (Stock et al., 2023; Wolf et al., 2025). The recent GOCSMA pipeline (genomic optimum contribution selection and mate allocation; Waldmann, 2025) also selects parents by continuous OCS first, but its mate-allocation step chooses the matings, and with them the number of matings of each parent, in one optimization. Other methods work with whole numbers from the start. EVA (Berg et al., 2006; Henryon et al., 2015) searches over whole numbers of matings per candidate with an evolutionary algorithm, with a penalty on average relationship in place of a constraint, and mates are allocated afterwards, as in a recent study of small pig conservation populations (Zhao et al., 2025). With it, Henryon et al. (2015) found that allocating matings to sires in multiples of 5 to 20, among 300 matings, kept most of the additional long-term gain of unrestricted OCS over truncation selection, and that multiples of 50 and 100 did not. Fernández and Toro (1999) posed the choice of parents and of their integer numbers of offspring, trading response against coancestry, as integer linear and quadratic programs, solved by mathematical programming and by simulated annealing; they noted, without showing data, that rounding the continuous solution to the nearest integers gave quite good solutions. Fernández et al. (2001) chose numbers of offspring per pair by simulated annealing. Mate selection decides selection and mating together: Jansen and Wilton (1985) chose mating pairs by linear programming on predicted progeny merit, Toro and Pérez-Enciso (1990) posed it as an integer linear program with a bound on the average coancestry of the mated pairs, Kinghorn (2011) gave a general mate-selection algorithm, and AlphaMate (Gorjanc and Hickey, 2018) searches over whole mating plans; in dairy herds, allocating mates with genomic relationships reduced the inbreeding of the progeny at little cost in merit (Pryce et al., 2012). In conservation programs, choosing contributions and matings in one step was as effective as doing it in two (Fernández et al., 2001), and Endelman (2025), in simulations with dominance, found little long-term advantage of optimum mate allocation over OCS followed by random mating, with continuous contributions. In tree breeding, the selection of a fixed number of equally contributing parents under a group-coancestry constraint has been solved exactly by branch-and-bound and mixed-integer conic methods (Mullin and Belotti, 2016; Safarina et al., 2019) and approximately from conic relaxations (Safarina et al., 2020).

We call this conversion the rounding step, whatever form it takes. Apart from the remark of Fernández and Toro (1999) and the long-term cost of coarse restrictions on sires measured by Henryon et al. (2015), we know of no measurement of how much gain the rounding step costs in one generation against the best plan in whole matings under the same constraints, or of how this cost depends on the size of the program. Heuristic searches return a plan but no guarantee of how far it is from the best one. With few matings the question matters, because each mating is then a large share of an animal’s contribution.

This paper addresses it in a deliberately narrow setting: one generation, additive merit of a single trait or index, the classical group-coancestry constraint, limits on the number of matings per animal, every sire allowed with every dam, and the same expected number of progeny from every mating, so that matings and offspring count alike. Limits on the inbreeding of individual progeny, non-additive merit, pairs that cannot be mated and logistic restrictions, which are the usual reasons for mate selection, are outside it. In this setting expected gain and group coancestry depend on the mating plan only through the number of matings of each animal. The best plan is then the best set of whole mating counts, and continuous OCS with the same limits bounds its gain from above. The gain that any method can add to a sequential plan that meets its constraints, however its whole numbers were obtained, is therefore at most the gap between that plan and the continuous optimum, and one convex solve measures it. We compute this bound on a public benchmark, two simulated populations and one line of real pig genotypes, with the number of matings varied from 30 to 1 000, and on small candidate sets of 25 sires and 75 dams, simulated or drawn from the pig line, and relate it to the lowest group coancestry that the number of matings allows. Because the bound is not the loss itself, we compare it with what a simple local search on the mating counts and a mixed-integer solver recover. Finally, we describe two checks on the final plan on which any such comparison depends, with the published GOCSMA pipeline as an example of a plan that fails one of them.

## 2 Materials and Methods

### 2.1 Problem and notation

Let *S* and *D* be the candidate sires and dams, with *n_S_* and *n_D_* animals. Candidate *k* has breeding value *µ_k_* (true or estimated), and **G** is the genomic relationship matrix of all candidates, computed by the first method of VanRaden (2008) with allele frequencies of the candidates themselves, so that relationships are expressed relative to the candidate cohort and are negative for pairs less related than average. **G** is positive semidefinite, which makes the group-coancestry constraint convex. A mating plan assigns *x_ij_ ≥* 0 matings (integer) to sire *i* and dam *j*, with *N* matings in total, at most Cap*_d_* matings per dam and at most Cap*_s_* per sire. Candidate *k* then has *n_k_* matings (the row or column sum of the plan). Every mating is taken to give the same expected number of progeny, so the contribution of candidate *k* is *w_k_* = *n_k_/*(2*N*) and the contributions of each sex sum to one half. Three quantities describe a plan:

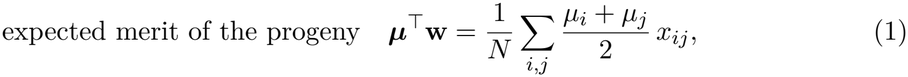

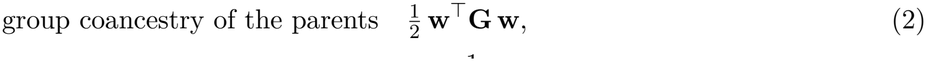

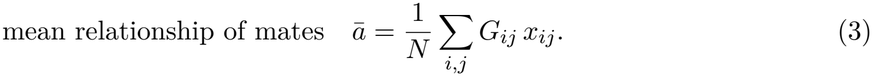

Genetic gain is the expected merit of the progeny minus the mean breeding value of the candidates. The group coancestry is the quantity bounded in OCS (Meuwissen, 1997); it averages over all pairs of parents, including an animal with itself and pairs of the same sex. Half of *a̅* is the expected inbreeding of the progeny relative to the candidate cohort. The first two quantities depend on the plan only through the contributions; the third depends on who is mated to whom. The bound on group coancestry is written *θ* and called the coancestry budget.

### 2.2 The sequential pipeline

Stage 1 is continuous OCS with bounds on contributions:

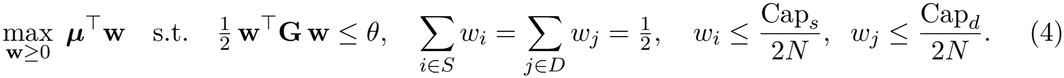

Contributions below 10^−4^ are set to zero and the rest rescaled within sex, as in GOCSMA. The contributions are then rounded to integer mating counts that sum to *N* in each sex: 2*Nw_k_*, held at the animal’s limit where rescaling has pushed it above, is rounded down and the remaining matings go to the animals with the largest remainders, skipping animals already at their limit. Stage 2 allocates mates with these counts fixed, by minimum-coancestry mating (Sonesson and Meuwissen, 2000):

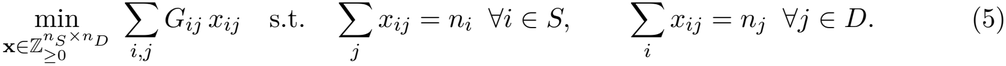

We call this the *capped pipeline*. Its final plan respects the mating limits, but rounding moves its group coancestry away from *θ*. Apart from the threshold and the limits per animal, its rounding is that of the function noffspring of optiSel (Wellmann, 2019) with the remainder allocated deterministically; by default that function allocates the remainder at random. We applied both to the stage-1 contributions for comparison (Section S3).

The *budget-search pipeline* adds one step, the *budget search*: the value of *θ* given to stage 1 is lowered until the rounded plan has group coancestry at most the stated *θ*, and then moved back toward *θ* by a few bisection steps while the plan stays within it (Section S1 of the Supporting Information). Its final plan satisfies every stated constraint, but the search is a heuristic and can leave part of the budget unused.

#### Rounding by local search

Both pipelines round each animal’s contribution separately. Starting from a plan in whole matings, the local search instead moves one mating at a time from one animal to another of the same sex. While the plan is over the budget it makes the move that brings it within the budget at the smallest loss of gain, or else the move that loses the least gain per unit of group coancestry removed; once within the budget it makes the move that adds the most gain while keeping the budget and the limits, and when no single move helps it tries pairs of moves in which the second restores the budget. It stops when no move improves the gain. The change that a move makes to *n*^T^**G***n* is computed from the stored vector **G***n* and three entries of **G**, so the search takes seconds and needs no solver. The first phase alone, applied to the plan of the capped pipeline, gives the *repaired plan*, which brings a rounded plan within the budget without a new solve of stage 1. The full search was started from the repaired plan and from the plan of the budget-search pipeline, and the better result kept; mates were then allocated by Equation (5).

Two further pipelines serve as cases for the checks of Section 2.4. The first is the published GOCSMA pipeline (Waldmann, 2025), run with its own models and solvers at the six budgets of our grid, its script adapted only to read local files, loop over the budgets, skip plotting and output the group coancestry of its final plan (Section S2). Its mate-allocation stage chooses the matings among the selected animals by minimizing a contribution-weighted sum of pair relationships, subject to limits per dam and per pair (one mating per pair in its binary variant, three in its integer variant), so the number of matings of each parent, and with it the contributions, follow from that choice; Waldmann (2025) describes the matings as proportional to the contributions, but no constraint of the model makes them so. The second, the *uncapped control*, is the capped pipeline without the upper bounds in Equation (4), so the limit on matings per dam is never given to it.

### 2.3 Integer OCS and its relation to the pipeline

The joint problem with the group-coancestry constraint chooses the mating plan directly:

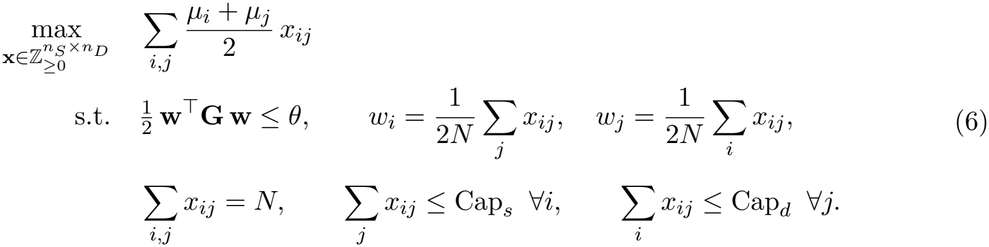

It is a convex mixed-integer program with *n_S_ ×n_D_* integer variables, 2.6 million on QTLMAS2010.

#### Proposition 1

*The objective and every constraint of Equation (6) depend on the mating plan only through the mating counts n_k_. Any two plans with the same counts are both feasible or both infeasible and have the same objective value*.

This is the familiar fact that, under an additive model and with the same expected number of progeny from every mating, the expected merit of the progeny and the group coancestry of the parents do not depend on the mating design, which is why OCS can be done before mating; here it turns Equation (6) into a much smaller problem.

#### Lemma 2

*Let n assign non-negative integer mating counts to sires and dams with* Σ*_i_*_∈_*_S_ n_i_* = Σ*_j_*_∈_*_D_ n_j_* = *N. If every sire may be mated to every dam and a pair may be mated more than once, there is an integer mating plan with these counts*.

By Proposition 1 and Lemma 2, Equation (6) has the same optimal value as *integer OCS*, the problem in the mating counts alone:

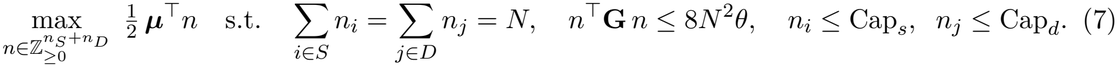

It has *n_S_* + *n_D_* integer variables (3 226 on QTLMAS2010), and a mating plan with the optimal counts is obtained by Equation (5). If some pairs cannot be mated, or matings per pair are limited, a plan with given counts need not exist (whether it does is a flow problem), and Equation (7) is then a relaxation of the joint problem. Substituting *n* = 2*N* **w** in Equation (7) and dropping the integrality requirement gives Equation (4), up to the factor *N* in the objective, so stage 1 is the continuous relaxation of integer OCS.

#### Corollary 3

Suppose that at least one integer plan satisfies the constraints of Equation (6) at a budget θ. Let v^plan^ be the expected progeny merit of any such plan, v^int^(θ) the optimum of *Equations* (6) *and* (7), and v^cont^(θ) the optimum of stage 1, *Equation* (4), all expressed as **µ**^T^**w** (the objectives of Equations (6) *and* (7) divided by N). Then

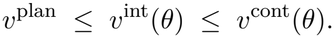

The proofs of the three statements are in Section S3. Two consequences are used below. A sequential plan that satisfies the stated constraints cannot have more gain than the optimum of Equation (7); a pipeline with more gain than that optimum has violated a constraint. The gain that joint optimization can add to a feasible sequential plan is at most *v*^cont^(*θ*) *− v*^plan^: what the plan lost by rounding, together with any budget it left unused. We call this the *relaxation bound* and computed *v*^cont^(*θ*) as a Lagrangian bound from the solution of stage 1 and the multiplier of its coancestry constraint, which is valid whatever the precision of the solve (Section S3).

We solved Equation (7) starting from the local search’s plan, with a time limit of 5 minutes per budget on the four large sets, where most solves stopped at the limit (Table S1), and of 2 minutes on the small candidate sets, with longer reruns of the solves that stopped there (Section S3). The integer optimum lies between the best plan found, by the solver or the local search, and the relaxation bound. The solver’s own bound depends on its tolerances, and we use it in three places only: to count the large-set solves that reached their tolerance, to measure the loss on the small candidate sets, and in the solves on reduced candidate sets described next. Statements in these places hold to the solver’s tolerances; every other upper bound in this article is the relaxation bound.

On the PIC line and QTLMAS2010 with 30 and 60 matings, where that interval was wide, we also computed a bound that uses the integer structure of the contributions, removed the candidates that it excludes from any better plan, and solved integer OCS on the rest (Section S9); on QTLMAS2010 this last step was run at only one of the three tightest budgets. Table 1 lists the plans and the quantities used in the rest of the article.

**Table 1.** Plans and quantities. Gains are ***µ***^T^**w** of a plan; bounds are given as a percentage of the gain of the plan they refer to.

| Term | Meaning |
|---|---|
| *Plans in whole matings* |  |
| Capped pipeline | Continuous OCS with the limits on matings as bounds on contributions, rounding by largest remainders, minimum-coancestry mating. Its group coancestry can end above or below *θ*. |
| Budget-search pipeline | The capped pipeline with the *θ* given to stage 1 lowered until the rounded plan is within *θ*; it can leave part of the budget unused. |
| Repaired plan | The capped pipeline’s plan brought within *θ* by moving single matings at the least loss of gain. |
| Local search | Single and paired moves of matings that raise gain within *θ* and the limits, from the repaired and the budget-search plans. |
| Integer OCS | Equation (7), solved from the local search’s plan; its optimum is the best plan in whole matings. |
| Uncapped control | The capped pipeline without the bounds on contributions (Section S10). |
| *Quantities* |  |
| Relaxation bound | Optimum of continuous OCS at *θ* minus the gain of a plan: the most that any plan in whole matings within *θ* and the limits could add to it. |
| Bound left | Relaxation bound above the best plan found by the local search or integer OCS or, where stated, above the local search’s plan alone. |
| Bound at the realized coancestry | Relaxation bound for the capped pipeline’s plan with *θ* set to the group coancestry that plan has. |
| Solver’s bound | Upper bound reported by the integer solver; used only where stated, and valid to its tolerances. |
| Coancestry floor | Smallest group coancestry of any plan with *N* matings that we found; an estimate from above of the lowest attainable. |
| Floor share | Coancestry floor divided by *θ*. |

### 2.4 Two checks on a final mating plan

For any integer mating plan, however produced, (i) compute the mating counts, the contributions *w_k_* = *n_k_/*(2*N*) and the group coancestry 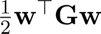, and compare it with the budget *θ* given to the optimization; (ii) tabulate the number of matings per sire and per dam and compare them with the limits of the program. Both use only the plan and the relationship matrix.

### 2.5 Data and design

Table 2 lists the four candidate sets. QTLMAS2010 (Szydłowski and Paczyńska, 2011) is a public simulated data set of 3 226 animals in five generations descended from 20 founders, with 9 723 SNP in the version distributed with GOCSMA and a true breeding value per animal. Following Waldmann (2025) we treat all animals as candidates, so that parents and their descendants are candidates together. The set is therefore a numerical test with a wide spread of relationships and does not represent a candidate list: OCS with overlapping generations takes account of the candidates’ ages, earlier selection and expected future contributions (Meuwissen and Sonesson, 1998), and gains measured from the mean of five generations partly reflect the genetic trend between them. Two populations were simulated with MoBPS (Pook et al., 2020), each with 500 male and 500 female candidates, 5 000 SNP and a trait with heritability 0.3, and true breeding values as merit: `field_500` (2 000 founders, three generations, mild selection) and `nucleus_500` (300 founders, six generations, intense selection). The fourth set is derived from the public genotypes of a nucleus pig line of PIC (Pig Improvement Company; Cleveland et al., 2012): 215 sires and 476 dams of that line with the estimated breeding values supplied with the data, which are taken as known (Section S4).

**Table 2.** Candidate sets. *σ_g_*: standard deviation of the candidates’ breeding values (standardized estimates on the PIC line); *σ*(*G_ij_*) and min *G_ij_*: spread and minimum of the off-diagonal genomic relationships; last column: share of sire–dam pairs with relationship below *−*0.05.

| Candidate set | sires | dams | *N* | *σ<sub>g</sub>* | *σ*(*G<sub>ij</sub>*) | min *G<sub>ij</sub>* | *G<sub>ij</sub>* < −0.05 |
|---|---|---|---|---|---|---|---|
| QTLMAS2010 | 1 631 | 1 595 | 150 | 8.45 | 0.102 | −0.318 | 33.2% |
| field_500 | 500 | 500 | 500 | 0.777 | 0.031 | −0.081 | 0.3% |
| nucleus_500 | 500 | 500 | 500 | 0.617 | 0.074 | −0.153 | 20.5% |
| PIC line | 215 | 476 | 150 | 1.00 | 0.072 | −0.194 | 21.7% |

Budgets were *θ ∈ {*0.005, 0.0075, 0.01, 0.015, 0.02, 0.03*}*, including the value 0.01 used by Waldmann (2025). Because **G** is centered on the candidates, equal contributions give a group coancestry near zero, and 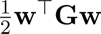 is the coancestry of the selected parents relative to the candidate cohort. OCS with a desired rate of inbreeding Δ*F* constrains the average coancestry relative to a base population to a value of the form *C_t_* = 1 *−* (1 *−* Δ*F*)*^t^* (Grundy et al., 1998; Sonesson et al., 2012), so that (*C_t_*_+1_ *− C_t_*)*/*(1 *− C_t_*) = Δ*F*. Taking the candidate cohort as the base sets *C_t_* to zero, and *θ* then plays the role of Δ*F* for one generation: the grid runs from a rate of about 0.5% to 3% per generation, and its upper half is looser than the rates of 0.5% to 1% usually aimed at (e.g. Sonesson et al., 2012; Henryon et al., 2019). This reading is approximate. The genomic relationships are relative to the current allele frequencies, not to a fixed base, and a constraint on genomic coancestry restricts changes in allele frequency at the markers, which do not translate one to one into the realized rate of inbreeding (Sonesson et al., 2012; Henryon et al., 2019). The largest bounds occurred at the tightest budgets, those closest to the usual targets (Section 3.2). Two settings for the dams were used: at most three matings per dam, as in GOCSMA, and at most one. With one mating per dam on the MoBPS populations, which have 500 dams and 500 matings, every dam is mated exactly once and only sire contributions are optimized, as in programs where every female is bred. Sires were not limited unless stated (Cap*_s_* = *N*); where they were, the limit was *N/*10 matings per sire.

The number of matings *N* was fixed at the values of Table 2 for the main comparisons and varied, with the candidate sets unchanged, over *N* = 30, 60, 100, 150, 300 and 600 on QTLMAS2010 and the PIC line and 50, 100, 150, 250, 500 and 1 000 on the MoBPS populations. With one mating per dam, without and with the limit per sire, *N* was 30, 60, 100 and 150 on QTLMAS2010 and the PIC line and 50, 100, 250 and 500 on the MoBPS populations. The two MoBPS structures were simulated three more times with other seeds and the comparison was repeated at *N* = 50, 100 and 500.

In all of these the few matings are drawn from several hundred or several thousand candidates, which a small program does not have. We therefore also simulated a small program with MoBPS: 100 founders and five generations in which 8 sires and 30 dams, selected on true breeding value, produce 25 male and 75 female offspring, the last generation being the candidate set (five replicates). On these sets we used *N* = 25, 50 and 100 with at most three matings per dam and 25, 50 and 75 with one. The design was repeated on a more closely related program (20 founders, 5 sires and 20 dams selected per generation) and on random subsamples of 25 sires and 75 dams of the PIC line, with **G** centered again on each, five sets each (Section S8).

A plan in *N* whole matings cannot have arbitrarily low group coancestry: each parent contributes in steps of 1*/*(2*N*), so with few matings the contributions cannot be spread over many animals. We call the smallest group coancestry that a plan with *N* matings can reach the *coancestry floor* and estimated it, for each set and *N*, as the smallest group coancestry of any plan we obtained, including those of a variant of the local search that only lowers group coancestry, started from each plan and from random plans (Section S1). The true floor is at most this estimate; we computed no lower bound on it. To compare cases with different *N* and *θ* we use the share of the budget that the floor takes, floor*/θ*. With the same budgets for every *N* that share rises as *N* falls, so we also set the budgets from the floor, *θ* = floor*/s* for shares *s* from 0.10 to 0.75, at *N* = 30 to 150 on QTLMAS2010 and the PIC line and *N* = 50 to 250 on the MoBPS populations (Section S6). Gain is reported in genetic standard deviations *σ_g_*, and differences in gain also as a percentage of the gain of the plan they are measured from.

### 2.6 Implementation

The models were written in AMPL (Fourer et al., 2003) and solved with Gurobi 13.0.1 (Gurobi Optimization, LLC, 2025) (continuous and integer OCS) and HiGHS (Huangfu and Hall, 2018) (mate allocation); versions, tolerances, the handling of the solver’s bounds and a comparison of stage 1 with optiSel are in Section S3. We did not use optiSel for stage 1 because its kinship constraint includes a term for the finite size of the next generation, which at the same nominal bound gave 0.4 to 0.5% less gain than ours, about as much as the bounds with 150 matings, and its solvers did not converge on QTLMAS2010. A script in the archive recomputes every number printed in the article and its Supporting Information from the stored result files.

## 3 Results

### 3.1 Bound on the rounding loss with 150 or 500 matings

Table 3 gives, for each budget *θ* with at most three matings per dam, the gain of the budget-search pipeline, what the local search and integer OCS added to it, and the relaxation bound on what any integer plan within the same budget and limits could add. On QTLMAS2010, with 150 matings, the bound was at most 0.0064 *σ_g_* (0.45% of the pipeline’s gain), and on the two MoBPS populations, with 500 matings, at most 0.0012 *σ_g_* (0.07%). The local search, which took seconds, added up to 0.0036 and 0.0010 *σ_g_*, and above the best plan found the bound left was at most 0.20% and 0.01% of gain. Integer OCS, started from the local search’s plan with five minutes per budget, reached the optimality tolerance in none of the solves of Table 3 and in 5 of the 42 solves at these numbers of matings over both tables, and improved on that plan in 7, by at most 0.007% of gain (Table S1).

**Table 3.** Budget-search pipeline, local search and integer OCS at the same budget *θ*, with at most three matings per dam. *Gain*: gain of the pipeline’s plan (*σ_g_*). *Local search* and *found*: gain added to it by the local search and by the best plan found. *Bound*: relaxation bound (Corollary 3), also in percent of the pipeline’s gain. *Left*: bound left above the best plan found (%). Difference columns in 10^−3^ *σ_g_*. No integer solve of this table reached its tolerance (Table S1).

| *θ* | gain (*σ<sub>g</sub>*) | local search | found | bound | bound (%) | left (%) |
|---|---|---|---|---|---|---|
| *QTLMAS2010 (N* = 150*)* |  |  |  |  |  |  |
| 0.005 | 1.447 | 3.6 | 3.6 | 6.4 | 0.45 | 0.20 |
| 0.0075 | 1.576 | 1.4 | 1.4 | 2.6 | 0.17 | 0.08 |
| 0.01 | 1.658 | 2.8 | 2.9 | 3.6 | 0.22 | 0.04 |
| 0.015 | 1.765 | 1.6 | 1.6 | 1.9 | 0.11 | 0.02 |
| 0.02 | 1.834 | 0.0 | 0.0 | 0.2 | 0.01 | 0.01 |
| 0.03 | 1.916 | 0.1 | 0.1 | 0.3 | 0.01 | 0.01 |
| *field_500 (N* = 500*)* |  |  |  |  |  |  |
| 0.005 | 1.603 | 1.0 | 1.0 | 1.2 | 0.07 | 0.01 |
| 0.0075 | 1.690 | 0.7 | 0.7 | 0.8 | 0.05 | 0.00 |
| 0.01 | 1.745 | 0.1 | 0.1 | 0.1 | 0.01 | 0.00 |
| 0.015 | 1.815 | 0.4 | 0.4 | 0.5 | 0.03 | 0.00 |
| 0.02 | 1.864 | 0.7 | 0.7 | 0.8 | 0.04 | 0.00 |
| 0.03 | 1.930 | 0.3 | 0.3 | 0.3 | 0.02 | 0.00 |
| *nucleus_500 (N* = 500*)* |  |  |  |  |  |  |
| 0.005 | 1.647 | 0.6 | 0.6 | 0.7 | 0.04 | 0.01 |
| 0.0075 | 1.741 | 0.4 | 0.4 | 0.5 | 0.03 | 0.00 |
| 0.01 | 1.801 | 0.7 | 0.7 | 0.7 | 0.04 | 0.00 |
| 0.015 | 1.876 | 0.9 | 0.9 | 0.9 | 0.05 | 0.00 |
| 0.02 | 1.929 | 0.2 | 0.2 | 0.2 | 0.01 | 0.00 |
| 0.03 | 1.997 | 0.1 | 0.1 | 0.1 | 0.00 | 0.00 |

Table 4 repeats the comparison on the PIC line and with one mating per dam. On the PIC line the bound was at most 0.21% of gain, and with one mating per dam at most 0.20% on QTLMAS2010 and 0.05% and 0.04% on field_500 and nucleus_500, where every dam is mated exactly once and only the sires’ mating counts are chosen. Over all sets and both settings the bound never exceeded 0.0064 *σ_g_* (0.45% of gain), or 0.20% above the best plan found (Tables S4 and S5).

**Table 4.** The comparison of Table 3 on the PIC line and with one mating per dam: range of the pipeline’s gain and the largest value of each other column over the six budgets, which can occur at different budgets. Differences in 10^−3^ *σ_g_*.

| Candidate set | per dam | gain (*σ<sub>g</sub>*) | local search | found | bound | bound (%) | left (%) |
|---|---|---|---|---|---|---|---|
| PIC line | at most 3 | 1.55–1.96 | 3.3 | 3.3 | 3.4 | 0.21 | 0.16 |
| QTLMAS2010 | at most 1 | 1.39–1.80 | 2.0 | 2.0 | 2.8 | 0.20 | 0.16 |
| field_500 | exactly 1 | 1.07–1.37 | 0.7 | 0.7 | 0.7 | 0.05 | 0.01 |
| nucleus_500 | exactly 1 | 1.17–1.50 | 0.4 | 0.4 | 0.5 | 0.04 | 0.01 |

Holding the budget exactly costs some gain. The capped pipeline, which lets rounding place the group coancestry, ended between 0.4% below and 4.4% above *θ* in the 18 cases of Table 3, and bringing its plan within the budget cost up to 0.0166 *σ_g_*(1.1% of gain) on QTLMAS2010 and at most 0.0021 *σ_g_* on the MoBPS populations. This cost reflects the lower group coancestry: at the group coancestry that the capped plan realizes, the bound on what an integer plan could add was at most 0.003 and 0.0002 *σ_g_*(Table S4).

### 3.2 Number of matings and the coancestry floor

With 150 or more matings the bound was small; with fewer it reached several percent of gain, and the local search lowered it. Figure 1 shows the bound as the number of matings is varied within each candidate set (Table S6). From 150 matings upward the bound for the budget-search plan was below half a percent of gain on every set and budget; for the repaired plan it was at most 0.75%, reached on the PIC line at 150 matings. For 21 of the 24 combinations of candidate set and number of matings the largest bound for the budget-search plan occurred at *θ ≤* 0.01, and in the other three all its values were below 0.06% of gain, so these maxima come from the budgets closest to the usual targets (Section 2.5).

**Figure 1.**
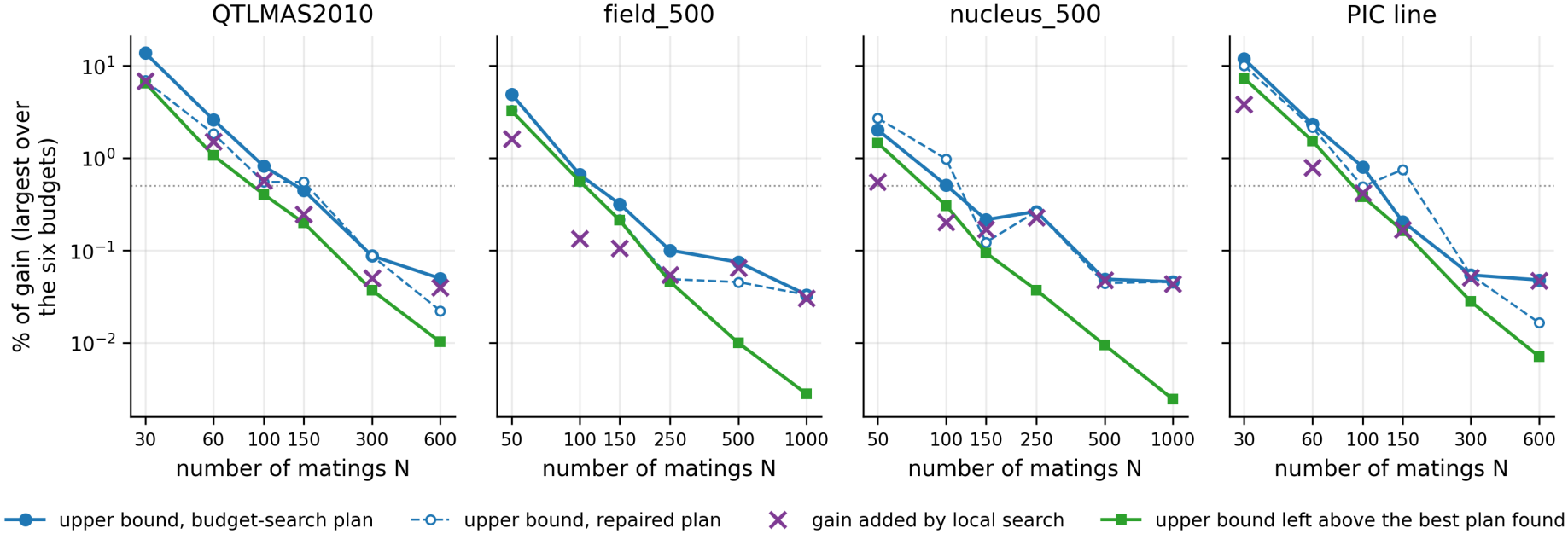
Relaxation bound against the number of matings *N*, with at most three matings per dam: largest value over the six budgets, in percent of gain. Blue, solid: budget-search plan. Blue, dashed: repaired plan. Green: bound left above the best plan found. Purple crosses: gain added to the budget-search plan by the local search. Dotted: half a percent. Both axes are logarithmic.

With fewer matings the bound grew quickly at the tightest budgets. For the repaired plan the largest bound was 6.85% on QTLMAS2010 and 9.91% on the PIC line at 30 matings, and 3.27% and 2.69% on field_500 and nucleus_500 at 50. The capped plan before the repair exceeded the budget by up to 62% and 46% at 30 matings on QTLMAS2010 and the PIC line (Section 3.5), and at the group coancestry it realized the bound for it was at most 3.96% and 3.61% of gain.

The budget-search plan had larger bounds on every set except nucleus_500: 13.67% on QTLMAS2010 and 11.76% on the PIC line at 30 matings, and 4.90% and 2.01% on field_500 and nucleus_500 at 50. Part of these bounds is budget that the search left unused: on QTLMAS2010 with 30 matings and *θ* = 0.005, where its bound was largest, the search accepted a stage-1 budget of 0.40 *θ*. For few matings we therefore take the repaired plan as the reference and report the budget-search plan beside it.

The local search added a large part of what the bound for the budget-search plan allowed: up to 6.76% of gain on QTLMAS2010 and 3.79% on the PIC line at 30 matings, and 1.61% and 0.55% on the MoBPS populations at 50. These gains are measured from the budget-search plan and so include the budget it left unused; above the best plan found, the largest bound left at 30 matings was 6.47% on QTLMAS2010 and 7.28% on the PIC line, little below the bound for the repaired plan on QTLMAS2010 and well below it on the PIC line; above the local search’s own plan it was 6.47% and 7.68%. Integer OCS improved on the local search’s plan in 9 of the 60 solves with 100 matings or fewer, most on the PIC line at 30 matings (4.17% of gain over the pipeline, against 3.79% for the local search), but only 1 of these solves reached the tolerance, and on QTLMAS2010 none explored more than 3 nodes (Table S1). At three combinations of set, number of matings and budget, all with 100 matings or fewer, the budget search returned no plan within the budget; the local search found one in each.

The bound increased with the share of the budget taken by the coancestry floor. Figure 2 plots all 252 combinations, including three further simulations of each MoBPS population, against the share of the budget taken by the floor (Table S8). Where the floor took less than 5% of the budget (159 combinations) the bound for the budget-search plan was at most 1.10% of gain (median 0.03%); between 5 and 10% (40) at most 2.58%; between 10 and 20% (33) at most 6.08%; and above 20% (20) from 0.54 to 13.67% (median 2.00%). All sets and replicate populations follow the same trend, with QTLMAS2010 highest at a given share, and with 150 matings or more the floor never took more than 8.1% of the budget. Above the best plan found the bound left was at most 0.40% of gain below a share of 5% and up to 7.28% (median 1.54%) above 20%, where the rounding loss itself is not known. The replicate populations gave values close to those of the first (Table S7): over the eight populations (four realizations of each structure) the largest bound for the budget-search plan was 1.91 to 4.90% of gain at 50 matings and 0.04 to 0.07% at 500.

**Figure 2.**
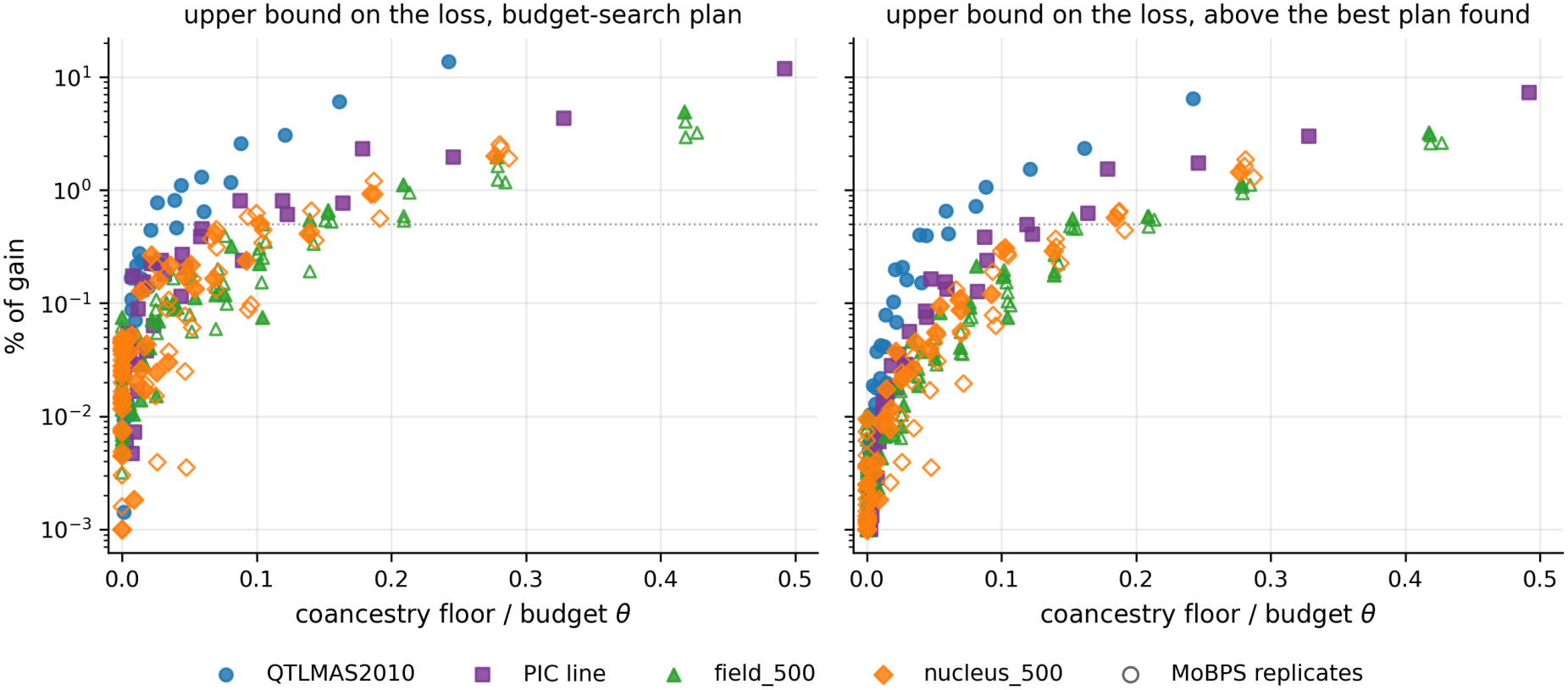
Relaxation bound (% of gain) against the share of the budget taken by the coancestry floor, for every combination of candidate set, number of matings and budget, with at most three matings per dam. Left: budget-search plan (three combinations without such a plan are not shown). Right: bound left above the best plan found. Hollow markers: three further simulations of each MoBPS population. Dotted: half a percent. The vertical axis is logarithmic; values below 0.001% are drawn at 0.001%.

With the same budgets for every *N* the share of the floor rose as *N* fell. Setting the budgets from the floor separates the effect of *N* from that of the share (Figure 3, Table S9). Within each candidate set the share ordered the bound left above the local search’s plan almost completely (rank correlation 0.96 to 0.99, against 0.50 to 0.74 in absolute value for *θ* itself). The bound left was at most 1.66% of gain at a share of 0.10 and 8.84% at 0.30, and 20.69 to 66.44% at 0.75. At a given share *N* still mattered, in a direction that depended on the set (Section S6). These differences are smaller than those across shares, and they rest on the floor estimate: the floor is the smallest group coancestry of any plan we found, so the true share in each case is at most the nominal one, and the estimate may be least accurate with few matings (Section S1).

**Figure 3.**
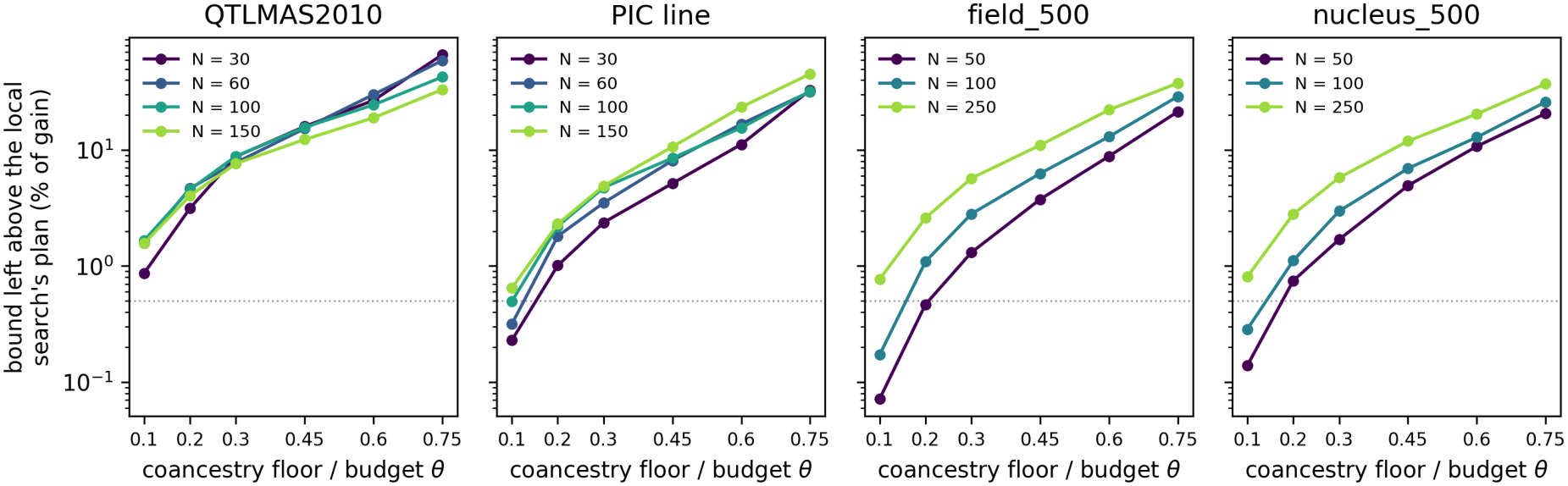
Budgets set from the coancestry floor, *θ* = floor*/s*: bound left above the local search’s plan (% of gain) against the share *s*, one line per number of matings *N*, with at most three matings per dam. Dotted: half a percent. The vertical axis is logarithmic.

On the PIC line and QTLMAS2010 with 30 and 60 matings, the bound that uses the integer structure and the removal of candidates that it allows (Section S9, Table S13) placed the best plans found within 0.01% and 0.60% of gain of the optimum, respectively, at budgets of 0.015 and above, to the solver’s tolerance. At the three tightest budgets the gap stayed open: with 30 matings and *θ* = 0.005 the best plan found is at most 5.89% of gain below the optimum on the PIC line and 6.45% on QTLMAS2010.

### 3.3 One mating per dam and a limit per sire

With at most one mating per dam (Table S10) the results were similar. The bound for the budget-search plan was at most 0.20% of gain from 150 matings and 0.81% at 100, and at 30 to 60 matings up to 9.31% for the repaired plan and 13.42% for the budget-search plan, with up to 7.04% left above the local search’s plan. The budget search returned no plan at 10 of the 192 combinations, so its largest bound is taken over fewer budgets and can be the smaller of the two. A limit of *N/*10 matings per sire was binding only at the loosest budgets and changed none of the largest bounds by more than 0.05 percentage points.

### 3.4 Small candidate sets

With 100 candidates the integer optimum can usually be found, so the loss itself, and not only its bound, can be measured. On the five simulated sets of 25 sires and 75 dams (Table S11) a plan within the budget was found at all 180 combinations of replicate, dam setting, number of matings and budget; the budget search returned none at 8 of them. With at most three matings per dam the bound for the budget-search plan had a median of 3.58%, 1.12% and 0.32% of gain at 25, 50 and 100 matings, and reached 22.89% (16.07% for the repaired plan) at 25.

Of the 180 integer solves, 153 reached the optimality tolerance within the time limit, and for these the rounding loss is known to that tolerance. The integer optimum exceeded the budget-search plan by a median of 0.43% of gain and at most 5.01%, where the relaxation bound had allowed a median of 0.73% and at most 8.14%. The local search’s plan was optimal in 109 of them and within 0.19% of the optimum in the rest, and the relaxation bound lay up to 3.50% (median 0.20%) above the optimum, a part of the bound that no plan in whole matings can reach. The 27 solves that stopped at the limit were all at the three tightest budgets; in 16 of them the solver found a better plan than the local search, by up to 0.83% of gain, and the bound left above the best plan found reached 10.28% (median 3.16%).

The two further structures gave similar results (Table S12). On one of the more closely related simulated sets no method found a plan within the budget with 75 matings, one per dam, at *θ* = 0.005, so 179 combinations remain, and 150 of these solves finished; the integer optimum exceeded the budget-search plan by a median of 0.36% and at most 3.13%, and the local search was optimal in 118 and within 0.62% in the rest. On the subsamples of the PIC line 134 of 180 finished, with a median loss of 0.42% and at most 3.35%, and the local search was optimal in 108 and within 0.18% in the rest; among the solves that stopped at the limit, the bound left above the best plan reached 22.28%.

These distances from the optimum hold for the solved cases, and the solved cases are not spread evenly over the budgets (Table S12, lower block). At the three loosest budgets all 270 solves of the three structures finished, and the local search’s plan was optimal in 220 of them and within 0.18% of the optimum in the rest. At the three tightest budgets 167 of 269 finished; in these the local search was optimal in 115 and within 0.62% in the rest. In 67 of the 102 solves that stopped at the limit, all of them at the three tightest budgets, the solver found a better plan than the local search, more often than in the solved cases at the same budgets (52 of 167). How close the local search comes to the optimum is therefore established at the looser budgets and for part of the cases at the tightest.

### 3.5 The two checks applied

The first check, recomputing the group coancestry of the rounded plan, applies to every sequential pipeline. The plan of the capped pipeline, which lets rounding place the group coancestry, exceeded the budget by at most 4.4% in the cases of Table 3 but by up to 62% on QTLMAS2010 and 46% on the PIC line with 30 matings (Section 3.2). The rounding function of optiSel, applied to the same contributions with the remainder allocated deterministically, returned plans with the group coancestry of the capped pipeline in 117 of the 144 combinations. With its default random allocation the plan was over the budget in 38 to 90% of draws, depending on the set and the number of matings: by at most 8.2% with 150 matings or more, and by up to 121% on QTLMAS2010 and 87% on the PIC line with 30 (Table S3).

The comparisons above concern plans that satisfy the stated constraints. The checks of Section 2.4 were also applied to the published GOCSMA pipeline, whose plans need not. Table 5 gives the group coancestry of its final plans on QTLMAS2010; the plans respect the limit of three matings per dam. At *θ* = 0.01, the setting of the published example, the group coancestry of the final plan exceeded the budget given to stage 1 by 74% in the integer variant and by 14% in the binary variant, and at the other budgets of our grid by up to 167% and 88%; the binary variant was below the budget at the three loosest budgets. The excess arises in the mate-allocation stage, which mates every dam selected in stage 1 up to the limit, whatever her stage-1 contribution, so the number of matings follows from the number of selected dams (219 at *θ* = 0.005, from 73 dams, down to 57 at 0.03), and chooses the sires of these matings to minimize a weighted sum of pair relationships with no constraint on group coancestry: 10 sires carry the 219 matings at *θ* = 0.005, one of them 54. GOCSMA reports as future coancestry the mean relationship of the mated pairs, weighted by their numbers of matings (Waldmann, 2025). It is negative for all of these plans and does not show the excess, because it measures the relationship between mates and is unaffected by how concentrated the use of the parents is. The excess follows from the objective of that stage, which the code implements as published; the first check detects it from the plan alone.

**Table 5.** Group coancestry of the final plans of the published GOCSMA pipeline on QTLMAS2010 against the budget *θ* given to its first stage (relative difference in parentheses). *Binary*: at most one mating per pair; *integer* : at most three; both mate the same dams the same number of times. Last three columns: matings, dams and sires of the integer variant’s plan. All rows are our runs of the published code, which reproduce the published gains at *θ* = 0.01 (Section S2).

| *θ* | binary | integer | matings | dams | sires |
|---|---|---|---|---|---|
| 0.005 | 0.0094 (+88%) | 0.0133 (+167%) | 219 | 73 | 10 |
| 0.0075 | 0.0105 (+41%) | 0.0167 (+123%) | 171 | 57 | 10 |
| 0.01 | 0.0114 (+14%) | 0.0174 (+74%) | 150 | 50 | 12 |
| 0.015 | 0.0148 (−1%) | 0.0229 (+53%) | 117 | 39 | 10 |
| 0.02 | 0.0179 (−11%) | 0.0253 (+27%) | 87 | 29 | 9 |
| 0.03 | 0.0236 (−21%) | 0.0314 (+5%) | 57 | 19 | 6 |

The second check, applied to the uncapped control, which is never given the limit of three matings per dam, found plans over that limit at every budget on all four sets, with up to 147 of 500 matings on one dam, and with more gain than the relaxation bound allows any plan within the limit (Section S10).

## 4 Discussion

### 4.1 The size of the bound and of the loss

Expected gain and group coancestry depend on the mating counts and not on the mating design, so the joint problem with a group-coancestry budget is OCS with integer mating counts, and the sequential pipeline differs from it only in how the contributions are made whole. The optimum of continuous OCS minus the gain of the final plan therefore bounds what any plan in whole matings could add, at the cost of one continuous OCS run. With 150 or more matings this bound was at most 0.75% of gain on every set (Section 3.2). In that range, for one generation and with group coancestry as the only constraint on diversity, optimizing selection and mating together could add little to OCS followed by rounding and minimum-coancestry mating. This agrees with Fernández et al. (2001), who found in simulated conservation programs that choosing integer numbers of offspring and matings in one step maintained as much genetic diversity as doing it in two.

With fewer matings and tight budgets the bound reached several percent of gain. The bound for our budget-search plan includes budget that the search left unused. Every relaxation bound ignores integrality and so overstates the loss, even for the repaired plan or the local search’s plan. The loss itself is known only where the integer problem was solved: on the small candidate sets it was at most 5.01% of gain for the budget-search plan and at most 0.62% after the local search, while the relaxation bound lay up to 3.88% above the optimum (Table S12). All solves at the three loosest budgets finished and 102 of 269 at the three tightest did not, so at the tightest budgets these values describe the cases that finished. On the PIC line and QTLMAS2010 with 30 matings and the tightest budget, the remaining loss lies between zero and 5.89% and 6.45% of gain, respectively.

The number of matings acted mainly through the coancestry floor. Continuous OCS can spread contributions thinly over many candidates to lower group coancestry; a plan in whole matings cannot, and the gap between the two widens as the budget approaches the smallest group coancestry that *N* matings can reach. The bound grew steadily with the share of the budget taken by the floor (Figure 2), most on QTLMAS2010, whose candidates span five generations. At a given share it still changed with *N* (Figure 3), but these differences rest on the floor estimate and are less certain than the ordering by share. Because the floor is an estimate, and both it and *θ* depend on the base of the relationship matrix, the share describes this study better than it guides a program, which can compute the bound directly. Where the budget is close to what the number of matings can reach, the bound is large, and an exact method can add the most there.

### 4.2 The local search

Both pipelines round each animal’s contribution separately; the local search evaluates each move on the whole plan. Where the bound for the budget-search plan was largest, the local search recovered a quarter to a half of what that bound allowed, part of it budget that the search had left unused, and it found a plan within the budget in every case where the budget search found none and some method found one. Where the optimum is known its plans were optimal or within 0.62% of it, and on the larger sets integer OCS improved on them by at most 0.37% of gain. The step takes seconds, needs no solver and could be added to existing software; in this setting it is a more practical improvement than a joint model. Where the bound stays far from the best plan, Equation (7), with one variable per candidate rather than one per pair, is the formulation to start from: with a hundred candidates it was solved in 437 of 539 cases, and with several hundred or several thousand candidates, removing those that the bound with the integer structure excludes made it solvable or nearly so at the looser budgets, but not at the tightest.

### 4.3 Checking the final plan

The bound holds for plans that satisfy the constraints, and the two cases of Section 3.5 are examples of plans that do not. In the GOCSMA case a mate-allocation stage that is free to choose how often each selected parent is used changes the contributions and, with them, the group coancestry that stage 1 had bounded. Waldmann (2025) reported the lower mean relationship of mates that integer matings give as an advantage; the group coancestry of the parents moves the other way. Any mate-allocation step that does not keep the mating counts fixed can be expected to have the same effect. In the uncapped control, a limit that is not given to the optimization is not respected, and the plan can then look better than any plan within the limit; established tools such as optiSel take such limits as bounds on contributions (Wellmann, 2019).

In both cases the quantity that the pipeline reported, the group coancestry of the continuous solution or the mean relationship of mates, did not reveal the problem, and recomputing group coancestry and matings per animal on the integer plan did. Even a correctly capped pipeline moves the group coancestry away from *θ* when it rounds, by much more with few matings (Section 3.5); whether to bring the plan within *θ*, at a cost in gain, depends on whether *θ* is a hard limit or a target. Because gain and group coancestry are fixed by the mating counts, the mating design is a free choice, which minimum-coancestry mating uses for the inbreeding of the progeny (Sonesson and Meuwissen, 2000); a report of a single plan from a joint model with only the group-coancestry constraint should therefore state how the design was chosen (Section S12). A model that bounds only the mean relationship of mates does not control group coancestry (Section S11).

### 4.4 Practical guidance

For a program that runs OCS in sequence, the results suggest the following procedure.

1. After rounding, and again after mate allocation, recompute the group coancestry and the number of matings per animal from the plan itself, not from the continuous solution (Section 3.5).
2. Give the optimization the limits the program has, on females in particular, as bounds on contributions.
3. Round the contributions to whole matings and improve the plan by a local search that moves single matings and keeps the budget and the limits.
4. Allocate mates by minimum coancestry, keeping the mating counts fixed.
5. Subtract the gain of the final plan from the optimum of continuous OCS at the same budget and limits: this is the most that any other plan in whole matings could add (here at most 0.21% of gain above the best plan found with 150 matings or more). Compute the continuous optimum for exactly the constraint the plan is held to, and from a Lagrangian bound if the solve may be inexact (Section S3); a constraint that differs slightly can move the optimum by as much as the bound (Section 2.6).
6. If the difference is large, consider whether the budget is close to what the number of matings allows; an exact solution of Equation (7) started from the local search’s plan, on the candidates that the bound of Section S9 does not exclude, can then narrow the gap.

### 4.5 Limitations

The study concerns one generation, additive merit and the group-coancestry constraint. It says nothing about the long-term consequences of the alternatives, about limits on the inbreeding of individual progeny, or about non-additive merit, for which the mating design does affect expected merit and the reduction to mating counts no longer holds. The bound holds for any candidate set, so a program can compute it in every generation, but over generations gain and the rate of inbreeding depend on the long-term genetic contributions of the parents (Woolliams et al., 1999), and the cumulative effect of the different parents that two plans select needs a simulation over generations. Lemma 2 requires that every sire can be mated to every dam and that a pair can be mated more than once; with forbidden pairs or a limit per pair, which are common in practice, Equation (7) and the relaxation still give upper bounds, but the mating step must verify that a plan with the chosen counts exists. Every mating was taken to give the same expected number of progeny; if that number differs between dams or pairs, contributions depend on who is mated to whom and not only on the mating counts, and the reduction does not hold as stated. Breeding values were true values on the simulated sets and estimates taken as known on the PIC line, so the effect of estimation error on the contribution pattern was not examined. The QTLMAS2010 candidates span five generations, which is not how candidates arise in practice, and the PIC candidates are animals already used as parents. Only the MoBPS structures were replicated, and the budgets correspond only approximately to rates of inbreeding (Section 2.5). Except in the small sets, few matings were drawn from several hundred or several thousand candidates, which is not the situation of a small program; the small sets cover two simulated structures and subsamples of one real line. Within OCS, a limit per sire was examined only with one mating per dam and at one value, *N/*10, which is loose. The coancestry floor is an estimate from plans we obtained, with no lower bound, so the shares in Figures 2 and 3 may be overstated. Where the bound and the best plan differ, the integer optimum is not known exactly; with few matings this is so at the tightest budgets, on the MoBPS populations at 50 matings and in the small-set cases where the solve did not finish. Apart from the GOCSMA pipeline, the only established tool we ran was the rounding function of optiSel, on our own stage-1 contributions. AlphaMate, EVA and MateSel (Kinghorn, 2011) search over whole numbers directly and were not run; the checks of Section 2.4 and the bound can be applied to their plans as they stand. The models were run through a commercial modeling language and solver; the relaxation bound needs only a solver for continuous OCS, which open-source packages provide, and the local search needs none.

## 5 Conclusions

For one generation, additive merit and a group-coancestry budget, with every sire allowed with every dam and the same expected progeny from every mating, the best plan in whole matings is OCS with integer mating counts followed by a free choice of mating design, and continuous OCS bounds its gain from above. The difference between continuous OCS and the gain of a final plan is therefore an upper bound on what any other plan within the same budget and limits could add, and it costs one continuous OCS run. On four candidate sets and our six budgets, this bound was at most 0.75% of gain with 150 matings or more, whichever way the plan was brought within the budget (0.45% for the budget-search plan). It grew as the budget approached the coancestry floor of the given number of matings, which explained most but not all of its dependence on that number. With 30 matings the largest bound for the rounded plan brought within the budget by single moves was 6.85% on QTLMAS2010 and 9.91% on the PIC line. The rounded plan before that repair exceeded the budget, and at the group coancestry it realized its bound was at most 3.96% and 3.61%; our budget search, which can leave budget unused, gave 13.67% and 11.76%. A local search that moves single matings, first to repair the rounded plan and then to improve it, took seconds and left 6.47% and 7.68%. On small candidate sets of three structures the integer problem was solved to the solver’s tolerance in 437 of 539 cases: in all 270 at the three loosest budgets and in 167 of 269 at the three tightest. In the solved cases the local search’s plans were optimal or within 0.62% of the optimum; in 67 of the 102 unsolved cases the solver found a better plan than the local search, so how close the local search comes to the optimum at the tightest budgets is established only in part. On QTLMAS2010 and the PIC line with 30 and 60 matings the best plans found were within 0.60% of the optimum at the looser budgets, by the solver’s bound. At the tightest budgets with few matings the remaining loss is not known. On these sets and budgets, in every case where the estimated floor took less than 5% of the budget, sequential OCS with such a rounding step and minimum-coancestry mating left a bound of at most 0.40% of gain. The final plan should always be checked by recomputing its group coancestry and its matings per animal, because a mate-allocation step that changes the contributions, or a limit that was not supplied, can leave the plan outside the constraints without any sign in the quantities usually reported. Limits on the inbreeding of individual progeny, pairs that cannot be mated and non-additive merit lie outside the setting studied here.

## Acknowledgments

The authors received no specific funding for this work. During the preparation of this work the authors used an AI assistant (Claude, Anthropic) for coding assistance, for producing the figures, for setting up the R data-simulation pipeline (MoBPS and optiSel), and for editing manuscript text. The authors reviewed and verified all code, results and text, and take full responsibility for the content of the publication.

## Ethics statement

Not applicable. The study uses a public simulated benchmark (QTLMAS2010), populations simulated with MoBPS and previously published pig genotypes (Cleveland et al., 2012); no new data were collected from animals and no human participants were involved.

## Author contributions

EST conceived the study, implemented the formulations, checks and experiments, analyzed the results and drafted the manuscript. JEGR contributed to the design of the computational study and the interpretation of the results and revised the manuscript. Both authors read and approved the final version.

## Data availability statement

The data that support the findings of this study, together with all AMPL model files, Python drivers, analysis scripts, per-solve solver logs, and the result files underlying every table and figure, are openly available in Zenodo at https://doi.org/10.5281/zenodo.24038353 (Salazar-Treviño and Gómez-Rocha, 2026) and on GitHub (https://github.com/eduardosalaz/ocs-ma). The QTLMAS2010 dataset is publicly available (Szydłowski and Paczyńska, 2011); the MoBPS-simulated populations are included in the archive together with the generating R configurations and seeds. The PIC genotypes are publicly available as File S1 of Cleveland et al. (2012); the candidate cohort derived from them and its build script are in the archive. The run of the published GOCSMA pipeline (Table 5) uses an adaptation of the published GOCSMA script with the same models, solvers and settings, changed only to read local files, loop over our budgets, skip plotting and output the group coancestry of the final plan; the adapted script is included. The models require an AMPL license; the integer linear programs run with the open-source HiGHS solver, and continuous and integer OCS require Gurobi or another solver for convex quadratic constraints.

## Supporting Information

Additional supporting information may be found online in the Supporting Information section at the end of the article: the budget search and the local search (Section S1), the mate-allocation stage of GOCSMA (S2), the proofs, the relaxation bound, solver settings and validation (S3), the PIC candidate set (S4), the per-budget values behind Tables 3 and 4 (S5), the values behind Figures 1 to 3 and the replicate populations (S6), one mating per dam and a limit per sire (S7), the small candidate sets (S8), the bound that uses the integer structure (S9), the uncapped control (S10), the mate-relationship model (S11) and the mating design at fixed mating counts (S12).

