## Supporting Information for "How much genetic gain is lost by rounding optimum contributions to whole matings? A one-generation upper bound for breeding programs of different size"

for


Sections, equations, tables, figures and theorems of this document carry the prefix S; items cited as “of the article” are in the main text. Terms and notation are those of the article. Gains are in genetic standard deviations $\sigma_g$ of the candidate set (8.45 trait units on QTLMAS2010, 0.777 on `field_500`, 0.617 on `nucleus_500`; on the PIC line, standard deviations of the estimated breeding values), except where a value is compared with a published one or states a numerical tolerance and is given in trait units. The sections broadly follow the order of the article’s Methods and Results.

#### S1 The budget search and the local search

**Budget search.** The budget-search pipeline of Section 2.2 of the article repeats the capped pipeline with a lowered stage-1 budget until the rounded plan is within the stated budget $\theta$. Let $\theta'$ be the budget given to stage 1, starting at $\theta' = \theta$.

1. Solve stage 1 at $\theta'$, set contributions below $10^{-4}$ to zero, rescale within sex, round to mating counts that respect the limits, and compute the group coancestry $c$ of the rounded plan.

2. If $c \leq \theta$, accept the plan. Otherwise replace $\theta'$ by $0.9995\,\theta'\theta/c$ and return to step 1, with at most 12 solves of stage 1 in steps 1 and 2.

3. If at least one value of $\theta'$ was rejected, bisect up to four times between the accepted value and the last rejected one, and keep the plan with the highest gain among those with $c \leq \theta$.

In the rounding, $2Nw_k$ is first held at the animal’s limit; if matings remain after the largest remainders have been served, they go to selected animals below their limit in order of contribution. The search ends without a plan if the 12 solves are used up, if stage 1 fails, or if the selected animals cannot take $N$ matings within their limits. Mates are then allocated once, for the accepted counts, by Equation (5) of the article. The group coancestry of the rounded plan is not a monotone function of $\theta'$, so the search returns a plan within the budget but not necessarily the best such plan, and it does not try values of $\theta'$ above $\theta$. Over the 42 plans of Tables S4 and S5 the accepted plan left between 0.02% and 1.8% of the budget unused. With few matings the search can cut the stage-1 budget far below $\theta$; on QTLMAS2010 with 30 matings and $\theta = 0.005$ it accepted a stage-1 budget of $0.40\,\theta$. On the PIC line with 30 and 60 matings it found no plan within the budget at $\theta = 0.03$, where the capped pipeline's plan exceeded the budget by less than 0.3%, and it found none on one replicate of `nucleus_500` (seed 202) with 100 matings at $\theta = 0.0075$. The local search found a plan within the budget in all three cases.

**Local search.** Let $n$ be the vector of mating counts and $q = n^\top \mathbf{G} n$, so that the plan is within the budget when $q \leq 8N^2\theta$. Moving one mating from animal $a$ to animal $b$ of the same sex changes the gain by $(\mu_b - \mu_a)/(2N)$ and $q$ by $2(s_b - s_a) + G_{aa} + G_{bb} - 2G_{ab}$, where $s = \mathbf{G}n$; after a move $s$ is updated with two columns of $\mathbf{G}$. All moves of one sex are evaluated at once as a matrix over the animals with matings and those below their limit.

1. *Repair.* While $q > 8N^2\theta$, make the move that reaches the budget with the largest gain if one exists, and otherwise the move with the largest ratio of gain change to reduction in $q$ among those that reduce $q$ (most moves lose gain, so this is the smallest loss of gain per unit of $q$ removed). The repair gives up after 500 moves.

2. *Improvement.* Make the move with the largest gain among those that keep the plan within the budget and the limits. If none exists, consider, for each sex, the 60 moves with the largest gain that break the budget (120 in all), follow each with the best move in either sex that restores it, and make the best such pair if it adds gain. Stop when neither step adds gain. A move counts as adding gain if it adds more than $10^{-12}$ trait units.

The plan after step 1 alone, started from the capped pipeline's plan, is the *repaired plan* of the article. The full procedure was started from the repaired plan and from the budget-search plan, and the better result was kept. The moves took a few seconds per budget on all sets; our driver also solves stage 1 once per budget to rebuild the capped plan.

**Coancestry floor.** The same moves, with the gain ignored and $q$ minimized until no move lowers it, give a plan with small group coancestry. This descent was started from every plan stored for a set and $N$ (the plans of the budget-search pipeline, of the local search and of integer OCS at each budget) and from random plans within the limits (20 for $N \leq 150$, 5 above). The estimate of the coancestry floor used in the article and reported in Table S6 is the smallest group coancestry over the results of these descents and all plans obtained for that set and $N$, including those of the capped pipeline. As it is attained by a plan, the true floor is at most this value. A single descent gave values up to about 10% higher at the smallest $N$. We computed no lower bound. The smallest group coancestry of continuous contributions does not serve as one: it is zero or close to it on a relationship matrix centered on the candidates, since equal contributions of all candidates of each sex give a group coancestry near zero.

#### S2 The mate-allocation stage of GOCSMA

GOCSMA (Waldmann, 2025) selects parents by continuous OCS and then solves a mate-allocation problem that differs from Equation (5) of the article. Let $c_i$ and $c_j$ be the stage-1 contributions of the selected sires and dams (those above the threshold of $10^{-4}$) and $M_{ji}$ the number of matings of dam $j$ with sire $i$. The stage solves

$$\min_{M} \sum_{i,j} c_j \, G_{ij} \, c_i \, M_{ji} \quad \text{s.t.} \quad \sum_{i} M_{ji} \leq \text{Cap}_d \;\; \forall j, \qquad M_{ji} \in \{0, 1, \ldots, M_{\max}\}, \tag{S1}$$

with $M_{\max} = 1$ in the binary variant and $M_{\max} = 3$ in the integer variant. The published script also has a minimum number of matings per sire, set to zero, which we did not change. A dam is mated $\text{Cap}_d$ times whenever enough selected sires have a negative relationship with her ($\text{Cap}_d/M_{\max}$ of them), and in these runs every selected dam was; the total number of matings is not fixed, and the mating counts of sires and dams, and therefore the contributions of the final plan, are outcomes of this stage. Equation (S1) has no constraint on group coancestry.

Waldmann (2025) reports results on QTLMAS2010 at $\theta = 0.01$ and $\theta = 0.001$. Table 5 of the article was obtained by running an adaptation of the published code at the six budgets of our grid, with the same models, solvers and settings, changed only to read local files, loop over the budgets, skip plotting and compute the group coancestry of the final plan (`julia/audit_gocsma_julia.jl`); $\theta = 0.001$, below the range of our grid, was not run. At $\theta = 0.01$ the run reproduces the published gains (13.73 trait units for the binary and 14.10 for the integer variant). We also implemented the pipeline independently (Gurobi for stage 1, HiGHS for Equation (S1)). At $\theta = 0.01$ the binary variant of this implementation gives a gain of 13.72 trait units and a mean relationship of mates (the future coancestry $\theta_f$ of Waldmann 2025) of $-0.106$, against the published 13.73 and $-0.106$; the integer variant gives 14.20 and $-0.119$ against 14.10 and $-0.122$. The group coancestry of the final plans agrees with Table 5 of the article to four decimals at $\theta = 0.01$. At other budgets the two stage-1 solvers select slightly different sets of parents and the excess over the budget differs: for the integer variant, $+187\%$ in our implementation against $+167\%$ with the published code (Table 5 of the article) at $\theta = 0.005$, and $+19\%$ against $+27\%$ at $\theta = 0.02$.

#### S3 Bounds, tolerances, software and validation

**Proofs of the statements of Section 2.3 of the article.** *Proposition 1.* By Equation (1) of the article the objective equals $N\boldsymbol{\mu}^\top \mathbf{w}$. The group coancestry is a function of $\mathbf{w}$, and the total and the limits per animal are statements about row and column sums. *Lemma 2.* Give the first sire with remaining matings to the first dam with remaining matings, as many times as both allow, and repeat. Each step exhausts a sire or a dam and the totals agree, so the process ends with all counts met. *Corollary 3.* The first inequality is optimality. For the second, the contributions of every plan feasible for Equation (6) of the article satisfy the constraints of Equation (4), which maximizes the same objective over continuous contributions.

**Relaxation bound.** Write stage 1 with breeding values centered on the candidate mean, so that its objective $f(\mathbf{w}) = \boldsymbol{\mu}^\top \mathbf{w}$ is the gain, as the maximum of $f$ over the polytope $P$ of contributions (sex sums of one half, upper bounds per animal) subject to $\mathbf{w}^\top \mathbf{G} \mathbf{w} \leq 2\theta$. For any $\lambda \geq 0$, weak duality gives

$$v^{\text{cont}}(\theta) \;\leq\; 2\lambda\theta + \max_{\mathbf{w} \in P} h(\mathbf{w}), \qquad h(\mathbf{w}) = \boldsymbol{\mu}^\top \mathbf{w} - \lambda\, \mathbf{w}^\top \mathbf{G} \mathbf{w},$$

and because $h$ is concave its linearization at any point $\mathbf{w}_0$ bounds it from above, so that

$$v^{\text{cont}}(\theta) \;\leq\; 2\lambda\theta + h(\mathbf{w}_0) + \max_{\mathbf{w} \in P} \nabla h(\mathbf{w}_0)^\top (\mathbf{w} - \mathbf{w}_0).$$

The last maximum is a fractional knapsack problem for each sex. We took $\mathbf{w}_0$ and $\lambda$ from the solver's solution of stage 1 and the multiplier of its coancestry constraint; neither needs to be exact for the inequality to hold. A term $2\lambda \max(0, -\lambda_{\min}(\mathbf{G}))$ covers negative eigenvalues of $\mathbf{G}$ at the level of rounding error. The bound exceeded the solver's objective value by at most $1.9 \times 10^{-4}$ trait units in every case.

**Integer OCS.** Equation (7) of the article was solved with a relative optimality tolerance of $10^{-6}$, eight threads (four on the small candidate sets), the plan of the local search as starting solution, a limit of 5 minutes per budget (2 minutes on the small candidate sets; the 146 small-set solves that stopped there were run again from the same starting plan, the 12 with the largest gaps for 20 minutes and the other 134 for 10, and the longer solve replaces the first in every table) and relaxations of the full quadratic constraint at every node (Gurobi parameter MIQCPMethod set to 0); with the default setting the solver works on a linear outer approximation, and its bound can then be weaker than the relaxation bound. The breeding values were centered on the candidate mean before the solve, so that the relative tolerance applies to the gain; on the MoBPS populations the trait mean is more than 100 genetic standard deviations. Table S1 lists, for every set and number of matings, how many of the six solves reached the tolerance, the number of nodes explored, the largest gap left between the solver's best plan and its own bound, and how often and by how much the solver improved on the local search's plan. Of the 102 solves, 6 reached the tolerance. On QTLMAS2010, with 3 226 integer variables, one node relaxation takes minutes: the 18 solves with 100 matings or fewer explored at most 3 nodes each, so they say little about how close the local search's plans are to the optimum on that set. A single solve of 60 minutes on QTLMAS2010 with 30 matings at $\theta = 0.005$ explored 98 nodes and found no better plan; its own bound was 6.28% of gain above the plan, against 6.47% for the relaxation bound. A further set of solves on the four large sets, started from the budget-search plan with a limit of 30 minutes per budget on QTLMAS2010, shorter limits on the other sets and the solver's default setting, is kept in the archive and is not used in the article, except that its plans were among the known plans from which Section S9 started (the best known plan in three of 24 cases). The solver's own bound on the integer optimum holds only to within its feasibility and cut tolerances, and in one solve of that set it was wrong by more than the optimality tolerance: on `field_500` with one mating per dam at $\theta = 0.02$ the solver reported an optimal plan, and the local search found a plan strictly within the budget with $1.3 \times 10^{-5}$ trait units more gain. The upper bounds in the article are therefore the relaxation bounds, which do not depend on solver tolerances. The solver's bound is used in the three places named in Section 2.3 of the article, which hold to those tolerances only: the count of solves that reached the tolerance (Table S1), the solves reported as finished on the small candidate sets (Section S8) and the bounds of Section S9 where the solver's bound is the smaller one. The solver's bound is listed in Tables S4 and S5 for reference. Every plan reported was checked independently for the totals, the limits and the budget.

**Table S1.** Integer OCS started from the local search's plan, six budgets per row, 5 minutes per budget. *Solved*: solves that reached the relative tolerance of $10^{-6}$. *Nodes*: range of the number of branch-and-bound nodes explored. *Gap*: largest final gap between the solver's best plan and its own bound (%). *Improved*: solves that returned a plan with more gain than the local search's, and the largest such improvement as a percentage of gain.

| Candidate set | per dam | $N$ | solved | nodes | gap (%) | improved | largest (%) |
| --- | --- | ---: | ---: | ---: | ---: | ---: | ---: |
| QTLMAS2010 | at most 3 | 30 | 0 | 1–3 | 6.465 | 0 | 0.000 |
| QTLMAS2010 | at most 3 | 60 | 0 | 1 | 1.061 | 0 | 0.000 |
| QTLMAS2010 | at most 3 | 100 | 0 | 1 | 0.404 | 0 | 0.000 |
| QTLMAS2010 | at most 3 | 150 | 0 | 1–3 | 0.197 | 1 | 0.007 |
| `field_500` | at most 3 | 50 | 0 | 335–472 | 3.100 | 1 | 0.000 |
| `field_500` | at most 3 | 100 | 0 | 334–398 | 0.532 | 0 | 0.000 |
| `field_500` | at most 3 | 500 | 0 | 282–427 | 0.009 | 1 | 0.000 |
| `nucleus_500` | at most 3 | 50 | 0 | 562–626 | 1.357 | 1 | 0.008 |
| `nucleus_500` | at most 3 | 100 | 0 | 330–532 | 0.284 | 2 | 0.010 |
| `nucleus_500` | at most 3 | 500 | 0 | 358–390 | 0.009 | 0 | 0.000 |
| PIC line | at most 3 | 30 | 1 | 1 141–2 302 | 6.879 | 3 | 0.369 |
| PIC line | at most 3 | 60 | 0 | 1 735–2 456 | 1.429 | 1 | 0.052 |
| PIC line | at most 3 | 100 | 0 | 1 728–1 879 | 0.350 | 1 | 0.005 |
| PIC line | at most 3 | 150 | 0 | 1 543–1 743 | 0.150 | 3 | 0.003 |
| QTLMAS2010 | at most 1 | 150 | 0 | 1–3 | 0.155 | 0 | 0.000 |
| `field_500` | at most 1 | 500 | 1 | 199–3 983 | 0.007 | 1 | 0.001 |
| `nucleus_500` | at most 1 | 500 | 4 | 161–4 120 | 0.006 | 1 | 0.001 |

**Other models.** The transportation problems of mate allocation have integral linear relaxations and were solved to optimality. The mate-relationship model (Section S11) was solved with the relative gap set to zero, because at loose bounds many plans lie within the default gap and the number of sires used is not determined by it. The runs with a limit per sire (Table S17) were solved over all pairs to the default relative gap of $10^{-4}$, so the gain of the row without a limit can differ in the last digit from the same case in Table S15.

**Software and hardware.** Models were written in AMPL (version 20250901) and run from Python 3.12 through `amplpy` 0.16. Continuous and integer OCS were solved with Gurobi 13.0.1 through AMPL, and with Gurobi 13.0.3 through its Python interface (`gurobipy`) in Section S9 and for one stage-1 solve of Section S8; mate allocation and the mate-relationship model with HiGHS 1.11 (runs before 13 August 2026) and 1.14.0 (later runs). The local search is written in Python with NumPy and needs no solver. The populations were simulated with MoBPS 1.13.15 in R 4.6.0. The published GOCSMA code was run in Julia 1.11.2 with the COSMO and SCIP solvers it calls. All runs used one laptop with an AMD Ryzen 9 7940HS processor.

**Validation of stage 1.** Continuous OCS as implemented here was compared with `opticont` of optiSel (Wellmann, 2019), with its augmented-Lagrangian solver, at $\theta = 0.01$ and without limits on matings per animal, on `field_500`, `nucleus_500` and a smaller MoBPS population of 200 males and 200 females (Table S2). The objective values agree to a relative difference of $10^{-4}$; Gurobi's are slightly higher because the two constraints differ. The kinship that optiSel constrains includes a term for the finite size of the next generation (1 000 by default, which we did not change), about 0.00025 here, so its solution meets its own constraint with equality at a group coancestry $\frac{1}{2}\mathbf{w}^\top\mathbf{G}\mathbf{w}$ of 0.00975. In gain, the objective minus the candidate mean, the difference is 0.4 to 0.5%: 1.419 against 1.414 trait units on the small population, 1.725 against 1.716 on `field_500` and 1.384 against 1.379 on `nucleus_500`. The sets of animals with contributions above $10^{-4}$ are identical on the small population and differ by three and two animals on the others. On QTLMAS2010, with 3 226 candidates, none of the three solvers of optiSel that we tried (`alabama`, `slsqp` and `cccp`) converged in the time allowed (30 minutes each for `slsqp` and `cccp`, two hours for `alabama`, the augmented-Lagrangian solver), and the comparison at that size is the reproduction of the published GOCSMA gains in Section S2.

**Table S2.** Continuous OCS at $\theta = 0.01$: this implementation (Gurobi) against optiSel. *Objective*: mean breeding value of the selected parents weighted by contributions, in trait units and including the trait mean. *Selected*: sires plus dams with contribution above $10^{-4}$.

| | This implementation | | optiSel | |
| --- | --- | --- | --- | --- |
| Population | objective | selected | objective | selected |
| 200 males, 200 females | 103.931 | 24 + 30 | 103.926 | 24 + 30 |
| `field_500` | 103.976 | 43 + 49 | 103.967 | 44 + 51 |
| `nucleus_500` | 108.812 | 29 + 30 | 108.806 | 27 + 30 |

**Rounding with optiSel.** The function `noffspring` of optiSel (version 2.1.0) turns contributions into whole numbers of offspring per animal: it rounds $2Nw_k$ down and gives one more to as many animals of each sex as are needed to reach $N$, those with the largest remainders (`random = FALSE`) or, by default, animals drawn at random with probabilities proportional to the remainders. It applies no threshold to small contributions and is not given the limits per animal. We passed it the stage-1 contributions of the capped pipeline at each budget, for every candidate set and number of matings of Table S6, once with the deterministic rule and with 100 seeds for the default, and evaluated the mating counts it returned (Table S3). The deterministic rule returned plans with the same group coancestry as the capped pipeline in 117 of the 144 combinations; the others differ little and occur where our threshold on small contributions changes the remainders. With the default rule the group coancestry of the plan was above the budget in 38 to 90% of the draws. With 150 matings or more it ended between 4.8% below and 8.2% above $\theta$; with 30 matings it reached 121% above $\theta$ on QTLMAS2010 and 87% on the PIC line. No plan exceeded three matings per dam, because stage 1 had been given that limit.

**Table S3.** Rounding of the stage-1 contributions by the function `noffspring` of optiSel, with at most three matings per dam in stage 1. Group coancestry of the rounded plan relative to $\theta$ (%), as a range over the six budgets. *Deterministic*: `random = FALSE`. *Capped pipeline*: the same quantity for our capped pipeline. *Same*: budgets at which the two plans have the same group coancestry. *Random*: the default of the function, range over the six budgets and 100 draws per budget. *Over*: share of those draws with group coancestry above $\theta$ (%).

| Candidate set | $N$ | deterministic | capped pipeline | same | random | over |
|---|---|---|---|---|---|---|
| QTLMAS2010 | 30 | +3.2 to +62.1 | +3.2 to +62.1 | 6 of 6 | −9.7 to +121.5 | 90 |
| | 60 | −2.4 to +12.9 | −2.4 to +12.9 | 6 of 6 | −8.2 to +34.7 | 76 |
| | 100 | −1.6 to +6.6 | −1.6 to +6.6 | 6 of 6 | −6.1 to +13.9 | 66 |
| | 150 | −0.1 to +4.4 | −0.1 to +4.4 | 6 of 6 | −4.8 to +8.2 | 58 |
| | 300 | −0.2 to +0.8 | −0.2 to +0.8 | 6 of 6 | −3.4 to +3.8 | 55 |
| | 600 | −0.1 to +0.1 | −0.2 to +0.1 | 3 of 6 | −1.8 to +1.4 | 38 |
| `field_500` | 50 | −0.1 to +18.3 | −0.1 to +18.3 | 6 of 6 | −6.7 to +45.5 | 79 |
| | 100 | −0.1 to +4.0 | −0.1 to +4.6 | 4 of 6 | −4.6 to +11.5 | 58 |
| | 150 | −0.4 to +1.9 | −0.4 to +1.9 | 6 of 6 | −4.5 to +6.1 | 52 |
| | 250 | −0.2 to +1.6 | −0.2 to +0.7 | 3 of 6 | −3.0 to +2.3 | 47 |
| | 500 | −0.6 to +0.3 | −0.4 to +0.3 | 3 of 6 | −1.9 to +1.2 | 46 |
| | 1000 | −0.2 to +0.1 | −0.2 to 0.0 | 4 of 6 | −0.7 to +0.5 | 43 |
| `nucleus_500` | 50 | −2.3 to +13.8 | −1.8 to +13.8 | 5 of 6 | −9.4 to +33.6 | 73 |
| | 100 | −0.4 to +4.1 | −0.2 to +4.1 | 3 of 6 | −6.8 to +10.4 | 58 |
| | 150 | 0.0 to +1.9 | 0.0 to +1.9 | 6 of 6 | −4.2 to +5.7 | 45 |
| | 250 | −1.7 to +0.9 | −1.7 to +0.9 | 5 of 6 | −3.0 to +3.7 | 55 |
| | 500 | −0.1 to +0.2 | −0.2 to +0.7 | 2 of 6 | −1.5 to +1.5 | 48 |
| | 1000 | −0.3 to +0.1 | −0.3 to +0.1 | 3 of 6 | −0.7 to +1.0 | 46 |
| PIC line | 30 | +0.2 to +45.5 | +0.2 to +45.5 | 6 of 6 | −11.4 to +87.2 | 88 |
| | 60 | 0.0 to +13.4 | 0.0 to +13.4 | 6 of 6 | −5.9 to +27.7 | 69 |
| | 100 | −1.4 to +2.5 | −1.4 to +2.5 | 6 of 6 | −5.1 to +19.2 | 65 |
| | 150 | −1.2 to +3.8 | −1.2 to +3.8 | 5 of 6 | −4.1 to +7.6 | 55 |
| | 300 | −0.5 to +0.7 | −0.5 to +0.7 | 6 of 6 | −3.9 to +3.0 | 51 |
| | 600 | −0.1 to +0.3 | −0.1 to +0.3 | 5 of 6 | −1.2 to +1.5 | 56 |

#### S4 The PIC candidate set

The public data of Cleveland et al. (2012) contain 3 534 genotyped animals of one PIC nucleus pig line with 52 843 SNP, a pedigree, and phenotypes and estimated breeding values for five traits. The files give no sex. The candidates are the genotyped animals that appear in the pedigree as a sire or as a dam and whose pedigree depth is at or above the median of those animals: 215 sires and 476 dams. Merit is the estimated breeding value supplied with the data for trait 5, the trait with the highest mean reliability among the candidates (0.887), centered and scaled to unit standard deviation over the candidates and treated as known. The relationship matrix was computed as for the other sets from the 51 947 SNP that are polymorphic among the candidates. Every candidate has already been used as a parent, so the set is a selected sample of the line and not a candidate list as a breeding program would draw it up. The design (candidates, trait, budgets, $N = 150$) was fixed before any optimization was run on this set.

#### S5 Per-budget values

Tables S4 and S5 give, for every budget, the values summarized in Tables 3 and 4 of the article. Column *at realized* gives a different quantity from the rest: how much the best integer plan could exceed the plan of the capped pipeline if the budget were set to the group coancestry that this plan actually has. It is the relaxation bound of that plan with stage 1 solved at its realized group coancestry.

**Table S4.** Per-budget comparison with at most three matings per dam. *Capped*: group coancestry of the capped plan relative to $\theta$. *Budget search*: group coancestry, gain ($\sigma_g$) and gain given up relative to the capped plan. *Local search* and *integer OCS*: gain added to the budget-search plan by the local search and by the best plan the solver found. *Relaxation bound*: at the capped plan's realized coancestry (for that plan) and at $\theta$ (for the budget-search plan; the upper bound used in the article). *Solver's bound*: for reference only. Columns 5 to 10 in $10^{-3}\,\sigma_g$.

| | capped | budget search | | | local | integer | relaxation bound | | solver's |
|---|---|---|---|---|---|---|---|---|---|
| $\theta$ | (% of $\theta$) | coancestry | gain | cost | search | OCS | at realized | at $\theta$ | bound |
| *QTLMAS2010 ($N = 150$)* | | | | | | | | | |
| 0.005 | +4.39 | 0.00497 | 1.4473 | 16.55 | 3.56 | 3.56 | 3.16 | 6.45 | 6.42 |
| 0.0075 | +0.68 | 0.00747 | 1.5759 | 3.27 | 1.37 | 1.37 | 1.41 | 2.61 | 2.59 |
| 0.01 | +1.52 | 0.00990 | 1.6583 | 7.06 | 2.77 | 2.89 | 0.68 | 3.59 | 3.56 |
| 0.015 | +0.48 | 0.01491 | 1.7650 | 2.68 | 1.60 | 1.60 | 0.40 | 1.91 | 1.90 |
| 0.02 | −0.02 | 0.02000 | 1.8339 | 0.00 | 0.02 | 0.02 | 0.15 | 0.19 | 0.18 |
| 0.03 | −0.10 | 0.02997 | 1.9162 | 0.00 | 0.14 | 0.14 | 0.05 | 0.25 | 0.24 |
| *`field_500` ($N = 500$)* | | | | | | | | | |
| 0.005 | +0.32 | 0.00498 | 1.6034 | 1.77 | 1.04 | 1.04 | 0.14 | 1.20 | 1.18 |
| 0.0075 | −0.36 | 0.00747 | 1.6895 | 0.00 | 0.70 | 0.70 | 0.06 | 0.77 | 0.76 |
| 0.01 | −0.05 | 0.00999 | 1.7445 | 0.00 | 0.08 | 0.08 | 0.03 | 0.12 | 0.11 |
| 0.015 | +0.14 | 0.01496 | 1.8155 | 0.69 | 0.44 | 0.44 | 0.01 | 0.46 | 0.46 |
| 0.02 | +0.07 | 0.01991 | 1.8642 | 0.87 | 0.73 | 0.73 | 0.01 | 0.75 | 0.75 |
| 0.03 | +0.22 | 0.02993 | 1.9303 | 0.61 | 0.30 | 0.30 | 0.00 | 0.32 | 0.32 |
| *`nucleus_500` ($N = 500$)* | | | | | | | | | |
| 0.005 | −0.25 | 0.00499 | 1.6466 | 0.00 | 0.57 | 0.57 | 0.15 | 0.73 | 0.72 |
| 0.0075 | +0.21 | 0.00749 | 1.7409 | 0.92 | 0.42 | 0.42 | 0.05 | 0.49 | 0.48 |
| 0.01 | +0.72 | 0.00997 | 1.8010 | 2.07 | 0.65 | 0.65 | 0.02 | 0.70 | 0.69 |
| 0.015 | +0.10 | 0.01493 | 1.8760 | 1.10 | 0.90 | 0.90 | 0.01 | 0.92 | 0.92 |
| 0.02 | +0.20 | 0.01998 | 1.9294 | 0.57 | 0.21 | 0.21 | 0.01 | 0.22 | 0.22 |
| 0.03 | +0.14 | 0.02998 | 1.9969 | 0.28 | 0.08 | 0.08 | 0.01 | 0.09 | 0.09 |
| *PIC line ($N = 150$)* | | | | | | | | | |
| 0.005 | +3.76 | 0.00499 | 1.5466 | 11.69 | 0.64 | 0.64 | 2.74 | 3.18 | 2.96 |
| 0.0075 | +1.50 | 0.00744 | 1.6637 | 6.12 | 2.08 | 2.08 | 0.91 | 3.01 | 2.85 |
| 0.01 | +1.53 | 0.00998 | 1.7390 | 4.05 | 0.43 | 0.49 | 0.63 | 1.10 | 0.94 |
| 0.015 | −1.23 | 0.01482 | 1.8270 | 0.00 | 2.50 | 2.50 | 0.22 | 2.81 | 2.73 |
| 0.02 | +0.91 | 0.01985 | 1.8868 | 3.38 | 1.45 | 1.47 | 0.10 | 1.67 | 1.59 |
| 0.03 | +0.92 | 0.02945 | 1.9620 | 5.07 | 3.28 | 3.28 | 0.03 | 3.41 | 3.34 |

**Table S5.** Per-budget comparison with one mating per dam. Columns as in Table S4. On the two MoBPS populations there are 500 dams and 500 matings, so every dam is mated once and only the mating counts of the sires are chosen.

| | capped | budget search | | | local | integer | relaxation bound | | solver's |
|---|---|---|---|---|---|---|---|---|---|
| $\theta$ | (% of $\theta$) | coancestry | gain | cost | search | OCS | at realized | at $\theta$ | bound |
| *QTLMAS2010 ($N = 150$, at most one mating per dam)* | | | | | | | | | |
| 0.005 | −0.14 | 0.00499 | 1.3874 | 0.00 | 0.63 | 0.63 | 2.40 | 2.78 | 2.78 |
| 0.0075 | −0.12 | 0.00749 | 1.5002 | 0.00 | 0.46 | 0.46 | 1.27 | 1.59 | 1.58 |
| 0.01 | +1.50 | 0.00992 | 1.5729 | 5.63 | 2.04 | 2.04 | 0.62 | 2.65 | 2.64 |
| 0.015 | +0.83 | 0.01490 | 1.6651 | 3.17 | 1.46 | 1.46 | 0.20 | 1.66 | 1.66 |
| 0.02 | −0.36 | 0.01993 | 1.7238 | 0.00 | 0.67 | 0.67 | 0.14 | 0.85 | 0.84 |
| 0.03 | −0.50 | 0.02985 | 1.7975 | 0.00 | 0.75 | 0.75 | 0.03 | 0.88 | 0.88 |
| *field_500 ($N = 500$, every dam mated once)* | | | | | | | | | |
| 0.005 | +0.26 | 0.00499 | 1.0724 | 0.92 | 0.41 | 0.41 | 0.06 | 0.49 | 0.48 |
| 0.0075 | −0.03 | 0.00750 | 1.1469 | 0.00 | 0.04 | 0.04 | 0.02 | 0.07 | 0.05 |
| 0.01 | +0.12 | 0.00998 | 1.1959 | 0.52 | 0.32 | 0.32 | 0.06 | 0.35 | 0.34 |
| 0.015 | +0.16 | 0.01494 | 1.2626 | 0.93 | 0.65 | 0.65 | 0.01 | 0.67 | 0.66 |
| 0.02 | −0.27 | 0.01995 | 1.3100 | 0.00 | 0.50 | 0.50 | 0.07 | 0.52 | 0.50 |
| 0.03 | −0.03 | 0.02999 | 1.3742 | 0.00 | 0.02 | 0.02 | 0.00 | 0.05 | 0.02 |
| *nucleus_500 ($N = 500$, every dam mated once)* | | | | | | | | | |
| 0.005 | −0.22 | 0.00499 | 1.1698 | 0.00 | 0.43 | 0.43 | 0.06 | 0.52 | 0.51 |
| 0.0075 | +0.13 | 0.00749 | 1.2549 | 0.51 | 0.25 | 0.26 | 0.05 | 0.30 | 0.28 |
| 0.01 | +0.15 | 0.00998 | 1.3096 | 0.66 | 0.39 | 0.39 | 0.01 | 0.41 | 0.39 |
| 0.015 | +0.17 | 0.01498 | 1.3818 | 0.56 | 0.25 | 0.25 | 0.01 | 0.27 | 0.25 |
| 0.02 | −0.07 | 0.01999 | 1.4328 | 0.00 | 0.10 | 0.10 | 0.00 | 0.12 | 0.10 |
| 0.03 | +0.22 | 0.02992 | 1.4971 | 0.63 | 0.32 | 0.32 | 0.00 | 0.34 | 0.32 |

### S6 Number of matings and replicates

Table S6 gives, for every candidate set and number of matings, the range over the six budgets of the group coancestry of the capped pipeline's plan relative to $\theta$, and the largest values over the budgets of: the relaxation bound for the capped plan at the group coancestry it realizes; the relaxation bound at $\theta$ for the budget-search plan and for the repaired plan; the gain added by the local search; the gain added by the best plan found by the local search or by integer OCS; and the relaxation bound left above the best plan found, which is an upper bound on what any plan could still add to it. The last column is the estimate of the coancestry floor (Section S1). Dividing it by $\theta$ gives the share used in Figure 2 of the article, and Table S8 gives the statistics by share that the article quotes. Table S7 repeats the comparison on three further realizations of each MoBPS structure. Two values that the article quotes are not columns of Table S6. Above the local search's own plan, without the plans of integer OCS, the largest bound left at 30 matings was 6.47% on QTLMAS2010 and 7.68% on the PIC line; it differs from the column *bound left* only where integer OCS improved on that plan. The budget at which each maximum of the column *search* occurs is not listed; it was $\theta \leq 0.01$ in 21 of the 24 rows.

**Table S6.** Number of matings $N$ varied within each candidate set, with at most three matings per dam; ranges and largest values are over the six budgets. *Plans*: budgets at which the budget search returned a plan. *Gain*: range for the budget-search plan ($\sigma_g$). *Capped plan*: range of its group coancestry relative to $\theta$ (%), and largest relaxation bound at the group coancestry it realizes (% of its gain). *Bound at* $\theta$: largest relaxation bound for the budget-search plan (*search*) and the repaired plan (*repair*), in percent of that plan's gain. *Local search* and *best found*: largest gain added to the budget-search plan by the local search, and by the best plan found by local search or integer OCS (– no integer solve), in percent. *Bound left*: largest relaxation bound above the best plan found (%). *Floor*: estimated coancestry floor (0 where a plan with group coancestry at or below zero was found).

| | | | | capped plan | | bound at $\theta$ | | local | best | bound | |
|---|---|---|---|---|---|---|---|---|---|---|---|
| Candidate set | $N$ | plans | gain | vs $\theta$ (%) | bound | search | repair | search | found | left | floor |
| QTLMAS2010 | 30 | 6 | 1.29–2.01 | +3.2 to +62.1 | 3.96 | 13.67 | 6.85 | 6.76 | 6.76 | 6.47 | 0.0012 |
| | 60 | 6 | 1.43–1.98 | −2.4 to +12.9 | 1.34 | 2.58 | 1.83 | 1.51 | 1.51 | 1.06 | 0.0004 |
| | 100 | 6 | 1.45–1.95 | −1.6 to +6.6 | 0.62 | 0.82 | 0.55 | 0.57 | 0.57 | 0.40 | 0.0002 |
| | 150 | 6 | 1.45–1.92 | −0.1 to +4.4 | 0.22 | 0.45 | 0.55 | 0.25 | 0.25 | 0.20 | 0.0001 |
| | 300 | 6 | 1.42–1.85 | −0.2 to +0.8 | 0.04 | 0.09 | 0.09 | 0.05 | – | 0.04 | $<$0.0001 |
| | 600 | 6 | 1.36–1.75 | −0.2 to +0.1 | 0.01 | 0.05 | 0.02 | 0.04 | – | 0.01 | $<$0.0001 |
| `field_500` | 50 | 6 | 1.83–2.49 | −0.1 to +18.3 | 2.31 | 4.90 | 3.27 | 1.61 | 1.61 | 3.23 | 0.0021 |
| | 100 | 6 | 1.87–2.35 | −0.1 to +4.6 | 0.50 | 0.66 | 0.56 | 0.13 | 0.13 | 0.56 | 0.0008 |
| | 150 | 6 | 1.84–2.26 | −0.4 to +1.9 | 0.21 | 0.32 | 0.22 | 0.11 | – | 0.21 | 0.0004 |
| | 250 | 6 | 1.78–2.14 | −0.2 to +0.7 | 0.05 | 0.10 | 0.05 | 0.05 | – | 0.05 | 0.0002 |
| | 500 | 6 | 1.60–1.93 | −0.4 to +0.3 | 0.01 | 0.07 | 0.05 | 0.06 | 0.06 | 0.01 | 0 |
| | 1000 | 6 | 1.34–1.65 | −0.2 to 0.0 | 0.00 | 0.03 | 0.03 | 0.03 | – | 0.00 | 0 |
| `nucleus_500` | 50 | 6 | 1.95–2.52 | −1.8 to +13.8 | 1.08 | 2.01 | 2.69 | 0.55 | 0.55 | 1.45 | 0.0014 |
| | 100 | 6 | 1.95–2.41 | −0.2 to +4.1 | 0.41 | 0.51 | 0.98 | 0.20 | 0.20 | 0.31 | 0.0005 |
| | 150 | 6 | 1.91–2.31 | 0.0 to +1.9 | 0.10 | 0.22 | 0.12 | 0.17 | – | 0.09 | 0.0003 |
| | 250 | 6 | 1.81–2.19 | −1.7 to +0.9 | 0.03 | 0.26 | 0.26 | 0.23 | – | 0.04 | 0.0001 |
| | 500 | 6 | 1.65–2.00 | −0.2 to +0.7 | 0.01 | 0.05 | 0.04 | 0.05 | 0.05 | 0.01 | 0 |
| | 1000 | 6 | 1.42–1.75 | −0.3 to +0.1 | 0.00 | 0.05 | 0.05 | 0.04 | – | 0.00 | 0 |
| PIC line | 30 | 5 | 1.44–2.09 | +0.2 to +45.5 | 3.61 | 11.76 | 9.91 | 3.79 | 4.17 | 7.28 | 0.0025 |
| | 60 | 5 | 1.57–2.02 | 0.0 to +13.4 | 1.16 | 2.33 | 2.14 | 0.78 | 0.78 | 1.53 | 0.0009 |
| | 100 | 6 | 1.58–2.03 | −1.4 to +2.5 | 0.43 | 0.80 | 0.49 | 0.42 | 0.42 | 0.38 | 0.0004 |
| | 150 | 6 | 1.55–1.96 | −1.2 to +3.8 | 0.18 | 0.21 | 0.75 | 0.17 | 0.17 | 0.16 | 0.0002 |
| | 300 | 6 | 1.43–1.79 | −0.5 to +0.7 | 0.03 | 0.05 | 0.05 | 0.05 | – | 0.03 | 0.0001 |
| | 600 | 6 | 1.24–1.58 | −0.1 to +0.3 | 0.01 | 0.05 | 0.02 | 0.05 | – | 0.01 | 0.0001 |

**Table S7.** Replicates of the two MoBPS structures (seed 42 is the realization used elsewhere). Largest values over the six budgets (over five where the budget search returned no plan at one), as a percentage of gain: relaxation bound for the budget-search plan, gain added by the local search, and relaxation bound for the best plan found.

| Structure | seed | $N$ | bound, pipeline | local search | bound left |
|---|---|---|---|---|---|
| `field_500` | 42 | 50 | 4.90 | 1.61 | 3.23 |
| `field_500` | 42 | 100 | 0.66 | 0.13 | 0.56 |
| `field_500` | 42 | 500 | 0.07 | 0.06 | 0.01 |
| `field_500` | 7 | 50 | 4.02 | 0.94 | 3.05 |
| `field_500` | 7 | 100 | 0.62 | 0.29 | 0.46 |
| `field_500` | 7 | 500 | 0.06 | 0.05 | 0.01 |
| `field_500` | 101 | 50 | 2.93 | 0.34 | 2.58 |
| `field_500` | 101 | 100 | 0.53 | 0.07 | 0.45 |
| `field_500` | 101 | 500 | 0.04 | 0.04 | 0.01 |
| `field_500` | 202 | 50 | 3.20 | 0.58 | 2.60 |
| `field_500` | 202 | 100 | 0.54 | 0.10 | 0.48 |
| `field_500` | 202 | 500 | 0.05 | 0.05 | 0.01 |
| `nucleus_500` | 42 | 50 | 2.01 | 0.55 | 1.45 |
| `nucleus_500` | 42 | 100 | 0.51 | 0.20 | 0.31 |
| `nucleus_500` | 42 | 500 | 0.05 | 0.05 | 0.01 |
| `nucleus_500` | 7 | 50 | 1.91 | 0.61 | 1.29 |
| `nucleus_500` | 7 | 100 | 0.44 | 0.18 | 0.26 |
| `nucleus_500` | 7 | 500 | 0.04 | 0.03 | 0.00 |
| `nucleus_500` | 101 | 50 | 2.37 | 0.50 | 1.86 |
| `nucleus_500` | 101 | 100 | 0.62 | 0.33 | 0.29 |
| `nucleus_500` | 101 | 500 | 0.04 | 0.03 | 0.01 |
| `nucleus_500` | 202 | 50 | 2.52 | 0.88 | 1.63 |
| `nucleus_500` | 202 | 100 | 0.34 | 0.18 | 0.28 |
| `nucleus_500` | 202 | 500 | 0.04 | 0.03 | 0.01 |

**Table S8.** The combinations of candidate set, number of matings and budget of Figure 2 of the article (those of Table S6 and of the replicates of Table S7), grouped by the share of the budget taken by the coancestry floor. *Cells*: number of combinations; *with plan*: those at which the budget search returned a plan, to which the next three columns refer. Relaxation bound for the budget-search plan and bound left above the best plan found, as percentages of gain.

| | | | bound, pipeline | | | bound left | |
|---|---|---|---|---|---|---|---|
| Floor/$\theta$ | cells | with plan | min | median | max | median | max |
| below 5% | 159 | 158 | 0.00 | 0.03 | 1.10 | 0.01 | 0.40 |
| 5 to 10% | 40 | 38 | 0.06 | 0.20 | 2.58 | 0.09 | 1.06 |
| 10 to 20% | 33 | 33 | 0.07 | 0.51 | 6.08 | 0.31 | 2.36 |
| above 20% | 20 | 20 | 0.54 | 2.00 | 13.67 | 1.54 | 7.28 |

**Budgets set as shares of the floor.** In the design above the budgets were the same for every $N$, so the share of the budget taken by the floor rose as $N$ fell, and the effects of $N$ and of the share cannot be separated. We therefore repeated the comparison with budgets set from the floor: for each candidate set and $N$, $\theta = \text{floor}/s$ with $s \in \{0.10, 0.20, 0.30, 0.45, 0.60, 0.75\}$, the floor being the estimate of Table S6, with at most three matings per dam, on $N = 30$, 60, 100 and 150 for QTLMAS2010 and the PIC line and $N = 50$, 100 and 250 for the MoBPS populations. The pipelines and the local search were run as before; integer OCS was not. At a given share the bound left above the local search's plan (Table S9, Figure 3 of the article) depended on $N$ in a direction that depended on the set. On the MoBPS populations the bound grew with $N$ at every share, and on the PIC line it was larger with the most matings than with the fewest; from a share of 0.30 on, the largest $N$ had 1.4 to 4.4 times the bound of the smallest, and at 0.10, where the bound on these sets was below 1%, up to eleven times. On QTLMAS2010 the largest $N$ had 0.5 to 0.9 times the bound of the smallest from a share of 0.30 on, although 30 matings gave the smallest bound at 0.10 and 0.20. Table S9 lists all 84 combinations.

**Table S9.** Budgets set as shares of the coancestry floor, $\theta = \text{floor}/s$, with at most three matings per dam. Relaxation bound left above the local search's plan, as a percentage of its gain, for each share $s$ of the budget taken by the floor.

| | | $\text{floor}/\theta$ | | | | | |
|---|---|---|---|---|---|---|---|
| Candidate set | $N$ | 0.10 | 0.20 | 0.30 | 0.45 | 0.60 | 0.75 |
| QTLMAS2010 | 30 | 0.87 | 3.14 | 8.78 | 15.96 | 26.78 | 66.44 |
| | 60 | 1.57 | 4.68 | 7.78 | 15.31 | 30.09 | 59.08 |
| | 100 | 1.66 | 4.56 | 8.84 | 15.68 | 24.51 | 42.65 |
| | 150 | 1.57 | 4.03 | 7.64 | 12.33 | 18.95 | 33.23 |
| PIC line | 30 | 0.23 | 1.01 | 2.37 | 5.16 | 11.19 | 32.85 |
| | 60 | 0.32 | 1.81 | 3.51 | 8.12 | 16.78 | 31.86 |
| | 100 | 0.50 | 2.20 | 4.74 | 8.53 | 15.56 | 32.09 |
| | 150 | 0.65 | 2.31 | 4.91 | 10.66 | 23.43 | 45.27 |
| `field_500` | 50 | 0.07 | 0.47 | 1.31 | 3.76 | 8.85 | 21.44 |
| | 100 | 0.17 | 1.09 | 2.81 | 6.29 | 13.04 | 28.97 |
| | 250 | 0.77 | 2.60 | 5.71 | 11.03 | 22.21 | 37.73 |
| `nucleus_500` | 50 | 0.14 | 0.75 | 1.69 | 4.93 | 10.75 | 20.69 |
| | 100 | 0.29 | 1.11 | 2.97 | 6.93 | 12.88 | 25.99 |
| | 250 | 0.81 | 2.80 | 5.77 | 11.94 | 20.45 | 37.12 |

### S7 One mating per dam and a limit per sire

Table S10 repeats the comparison of Table S6 with at most one mating per dam, so that a plan with $N$ matings uses $N$ dams, without a limit per sire and with at most $N/10$ matings per sire. The limits enter stage 1 as upper bounds on the contributions and the rounding, the local search and the relaxation bound in the same way as the limit per dam. The table also gives the numbers of sires and dams used by the local search's plans.

**Table S10.** Number of matings $N$ varied with at most one mating per dam, without and with a limit on matings per sire. *Budgets*: budgets, of six, at which a plan within the budget was found; *plans*: those at which the budget search returned one. *Bound at* $\theta$, *local search* and *floor* as in Table S6. *Bound left*: largest relaxation bound above the local search's plan (%). *Sires* and *dams*: range over the budgets of the numbers used by the local search's plan. The floor was estimated separately for each row, so the estimate without a sire limit can exceed the one with it, although the true floor cannot.

| | | limit | | | bound at $\theta$ | | local | bound | | | |
|---|---|---|---|---|---|---|---|---|---|---|---|
| Candidate set | $N$ | per sire | budgets | plans | search | repair | search | left | sires | dams | floor |
| QTLMAS2010 | 30 | none | 6 | 5 | 13.42 | 5.82 | 8.38 | 4.65 | 10–27 | 30 | 0.0012 |
| | 30 | 3 | 6 | 5 | 13.42 | 5.82 | 8.38 | 4.65 | 12–27 | 30 | 0.0013 |
| | 60 | none | 6 | 5 | 1.55 | 2.05 | 0.62 | 0.93 | 9–38 | 60 | 0.0005 |
| | 60 | 6 | 6 | 5 | 1.55 | 2.05 | 0.62 | 0.93 | 13–38 | 60 | 0.0004 |
| | 100 | none | 6 | 6 | 0.81 | 0.54 | 0.46 | 0.35 | 10–42 | 100 | 0.0002 |
| | 100 | 10 | 6 | 6 | 0.81 | 0.54 | 0.46 | 0.35 | 12–42 | 100 | 0.0002 |
| | 150 | none | 6 | 6 | 0.20 | 0.20 | 0.13 | 0.16 | 9–44 | 150 | 0.0001 |
| | 150 | 15 | 6 | 6 | 0.20 | 0.20 | 0.08 | 0.16 | 12–44 | 150 | 0.0001 |
| `field_500` | 50 | none | 6 | 4 | 2.22 | 2.03 | 0.23 | 1.98 | 5–41 | 50 | 0.0021 |
| | 50 | 5 | 6 | 5 | 2.22 | 2.03 | 0.23 | 1.98 | 10–41 | 50 | 0.0021 |
| | 100 | none | 6 | 6 | 0.27 | 0.25 | 0.05 | 0.22 | 5–38 | 100 | 0.0008 |
| | 100 | 10 | 6 | 6 | 0.27 | 0.25 | 0.05 | 0.22 | 10–38 | 100 | 0.0008 |
| | 250 | none | 6 | 6 | 0.09 | 0.05 | 0.09 | 0.03 | 5–37 | 250 | 0.0002 |
| | 250 | 25 | 6 | 6 | 0.05 | 0.05 | 0.02 | 0.03 | 10–37 | 250 | 0.0002 |
| | 500 | none | 6 | 6 | 0.05 | 0.04 | 0.05 | 0.01 | 5–34 | 500 | 0 |
| | 500 | 50 | 6 | 6 | 0.05 | 0.01 | 0.04 | 0.01 | 10–34 | 500 | 0 |
| `nucleus_500` | 50 | none | 6 | 6 | 1.71 | 1.21 | 0.77 | 0.93 | 5–30 | 50 | 0.0014 |
| | 50 | 5 | 6 | 6 | 1.71 | 1.21 | 0.77 | 0.93 | 10–30 | 50 | 0.0014 |
| | 100 | none | 6 | 5 | 0.42 | 0.23 | 0.23 | 0.19 | 5–33 | 100 | 0.0005 |
| | 100 | 10 | 6 | 6 | 0.42 | 0.21 | 0.23 | 0.19 | 10–33 | 100 | 0.0005 |
| | 250 | none | 6 | 6 | 0.08 | 0.04 | 0.07 | 0.03 | 5–36 | 250 | 0.0001 |
| | 250 | 25 | 6 | 6 | 0.08 | 0.04 | 0.07 | 0.03 | 10–36 | 250 | 0.0001 |
| | 500 | none | 6 | 6 | 0.04 | 0.04 | 0.04 | 0.01 | 5–36 | 500 | 0 |
| | 500 | 50 | 6 | 6 | 0.05 | 0.02 | 0.05 | 0.01 | 10–36 | 500 | 0 |
| PIC line | 30 | none | 6 | 5 | 3.05 | 9.31 | 0.92 | 7.04 | 8–29 | 30 | 0.0025 |
| | 30 | 3 | 6 | 5 | 3.05 | 9.31 | 0.92 | 7.04 | 10–29 | 30 | 0.0025 |
| | 60 | none | 6 | 6 | 1.09 | 1.51 | 0.47 | 0.88 | 9–33 | 60 | 0.0009 |
| | 60 | 6 | 6 | 6 | 1.09 | 1.51 | 0.21 | 0.88 | 10–33 | 60 | 0.0009 |
| | 100 | none | 6 | 6 | 0.56 | 0.27 | 0.32 | 0.24 | 7–33 | 100 | 0.0004 |
| | 100 | 10 | 6 | 6 | 0.56 | 0.27 | 0.32 | 0.24 | 10–33 | 100 | 0.0004 |
| | 150 | none | 6 | 6 | 0.18 | 0.11 | 0.09 | 0.09 | 7–36 | 150 | 0.0002 |
| | 150 | 15 | 6 | 6 | 0.18 | 0.11 | 0.10 | 0.09 | 10–36 | 150 | 0.0002 |

### S8 Small candidate sets

The small program was simulated with MoBPS from 100 founders (5 000 SNP on 10 chromosomes, 200 additive QTL per chromosome, heritability 0.3): in each of five generations 8 sires and 30 dams, selected on true breeding value, produced 25 male and 75 female offspring, and the fifth generation is the candidate set. Five replicates used seeds 42, 7, 101, 202 and 303. Merit is the true breeding value and $\mathbf{G}$ is computed from the 5 000 SNP as for the other sets. Table S11 pools the replicates and the budgets at which a plan within the budget was found. Integer OCS was started from the local search's plan with a limit of 2 minutes and four threads; solves that stopped at that limit were run again for 10 or 20 minutes (Section S3). Of the 60 solves in which the solver improved on the local search's plan, 44 reached the tolerance and 16 stopped at the limit.

**Table S11.** Small candidate sets (25 sires and 75 dams, five replicates), by limit on matings per dam and number of matings $N$. *Cells*: combinations of replicate and budget (30 in all) with a plan within the budget; *plans*: those at which the budget search returned one. *Search* and *repair*: relaxation bound for the budget-search and the repaired plan, median and largest value (% of that plan's gain). *Local search*: gain it added to the budget-search plan (%). *Integer OCS*: solves that reached the tolerance, solves that improved on the local search's plan, and the largest improvement (%). *Bound left*: relaxation bound above the best plan found (%).

| per | | | | search | | repair | | local search | | integer OCS | | | bound left | |
|---|---|---|---|---|---|---|---|---|---|---|---|---|---|---|
| dam | $N$ | cells | plans | med. | max | med. | max | med. | max | solved | improved | largest | med. | max |
| 3 | 25 | 30 | 29 | 3.58 | 22.89 | 1.79 | 16.07 | 1.67 | 11.44 | 17 of 30 | 13 | 0.79 | 1.68 | 10.28 |
| 3 | 50 | 30 | 29 | 1.12 | 4.81 | 0.51 | 3.29 | 0.50 | 2.53 | 23 of 30 | 16 | 0.37 | 0.30 | 2.25 |
| 3 | 100 | 30 | 30 | 0.32 | 1.25 | 0.11 | 1.25 | 0.26 | 1.14 | 28 of 30 | 13 | 0.08 | 0.07 | 0.36 |
| 1 | 25 | 30 | 28 | 2.49 | 18.65 | 1.02 | 9.35 | 0.65 | 9.53 | 25 of 30 | 5 | 0.83 | 1.02 | 8.32 |
| 1 | 50 | 30 | 30 | 0.88 | 3.30 | 0.47 | 3.30 | 0.36 | 2.50 | 30 of 30 | 9 | 0.19 | 0.25 | 1.17 |
| 1 | 75 | 30 | 26 | 0.91 | 2.58 | 0.26 | 1.62 | 0.71 | 2.45 | 30 of 30 | 4 | 0.06 | 0.16 | 0.67 |

**Two further structures.** To see whether these results depend on the simulated structure, the design was repeated on two further sets of five, each of 25 sires and 75 dams. The first is a more closely related small program, simulated as above but from 20 founders and with 5 sires and 20 dams selected in each generation; the 99th percentile of the off-diagonal genomic relationships was 0.33 to 0.43, against 0.29 to 0.31 in the first structure. The second consists of real animals: 25 sires and 75 dams drawn at random from the PIC line with seeds 42, 7, 101, 202 and 303, with their estimated breeding values and with $\mathbf{G}$ restricted to them and centered again on the subsample ($\mathbf{JGJ}$ with $\mathbf{J} = \mathbf{I} - \mathbf{1}\mathbf{1}^\top/100$), which is the matrix that the subsample's own allele frequencies would give up to the scaling constant. Table S12 summarizes the three structures in the same way. On one of the closely related sets no plan within the budget was found with 75 matings, one per dam, at $\theta = 0.005$. On one subsample of the PIC line the stage-1 solve failed at the same combination (75 matings, one per dam, $\theta = 0.005$) and was repeated with Gurobi's Python interface at its default tolerances; the relaxation bound computed from that solution is valid regardless of the tolerances. The lower block of the table gives the same quantities by budget. All 270 solves at the three loosest budgets reached the tolerance, against 167 of 269 at the three tightest, so the columns that describe solved cases (*LS opt.*, *LS gap*, *loss* and *over opt.*) cover every case at $\theta \geq 0.015$ and a part of them below.

**Table S12.** Small candidate sets of three structures (25 sires and 75 dams, five replicates each), pooled over dam settings, numbers of matings and budgets. *Cells*: combinations with a plan within the budget. *Solved*: integer OCS solves that reached the tolerance. *LS opt.* and *LS gap*: solved cases in which the local search's plan was optimal, and the largest distance of its plan below the optimum (% of gain). *Loss*: integer optimum above the budget-search plan (%), median and largest value. *Over opt.*: relaxation bound above the integer optimum (%). *Unsolved*: solves stopped at the limit, and the largest bound left above the best plan found in them (%). Lower block: the same by budget, the three structures pooled (15 sets).

| | | | | | | loss | | over opt. | | unsolved | |
|---|---|---|---|---|---|---|---|---|---|---|---|
| Structure | reps | cells | solved | LS opt. | LS gap | med. | max | med. | max | n | left |
| simulated, small program | 5 | 180 | 153 of 180 | 109 | 0.19 | 0.43 | 5.01 | 0.20 | 3.50 | 27 | 10.28 |
| simulated, closely related | 5 | 179 | 150 of 179 | 118 | 0.62 | 0.36 | 3.13 | 0.16 | 3.28 | 29 | 10.62 |
| drawn from the PIC line | 5 | 180 | 134 of 180 | 108 | 0.18 | 0.42 | 3.35 | 0.22 | 3.88 | 46 | 22.28 |
| *By budget, three structures pooled* | | | | | | | | | | | |
| $\theta = 0.005$ | 15 | 89 | 35 of 89 | 22 | 0.24 | 0.78 | 4.48 | 0.88 | 3.50 | 54 | 22.28 |
| $\theta = 0.0075$ | 15 | 90 | 59 of 90 | 36 | 0.62 | 0.84 | 3.16 | 0.46 | 3.88 | 31 | 8.37 |
| $\theta = 0.01$ | 15 | 90 | 73 of 90 | 57 | 0.13 | 0.64 | 5.01 | 0.30 | 2.77 | 17 | 4.26 |
| $\theta = 0.015$ | 15 | 90 | 90 of 90 | 75 | 0.18 | 0.32 | 3.17 | 0.19 | 1.64 | 0 | – |
| $\theta = 0.02$ | 15 | 90 | 90 of 90 | 71 | 0.10 | 0.31 | 2.65 | 0.13 | 0.82 | 0 | – |
| $\theta = 0.03$ | 15 | 90 | 90 of 90 | 74 | 0.15 | 0.19 | 3.16 | 0.07 | 0.41 | 0 | – |

### S9 A bound that uses the integer structure

The relaxation bound ignores that contributions come in steps of $1/(2N)$. On the small candidate sets, where integer OCS was solved, it lay up to 3.88% of gain above the integer optimum (Table S12), and on the large sets integer OCS could not close the gap within five minutes (Table S1). We therefore computed a second bound that keeps part of the integer structure, used it to remove candidates that cannot be in any better plan, and solved integer OCS on the remaining candidates.

**The bound.** Let $V = \{\mathbf{v} : \sum_{k \in \mathcal{S}} v_k = \sum_{k \in \mathcal{D}} v_k = 0\}$, on which differences of feasible contribution vectors lie, and let $\mathbf{D} = \mathrm{diag}(d_k)$ with $d_k \geq 0$ such that $\mathbf{G} - \mathbf{D}$ is positive semidefinite on $V$. Then $\mathbf{w}^\top \mathbf{G} \mathbf{w} = \mathbf{w}^\top (\mathbf{G} - \mathbf{D}) \mathbf{w} + \sum_k d_k w_k^2$; the first term is convex on the feasible set, and the piecewise linear interpolation of the square between consecutive integer values of $2Nw_k$ equals $w_k^2$ when $n_k = 2Nw_k$ is an integer and exceeds it otherwise. Replacing $w_k^2$ by that interpolation therefore keeps every plan in whole matings and gives a convex relaxation at least as tight as continuous OCS; it was solved with Gurobi through its Python interface (`gurobipy` 13.0.3), with $\mathbf{G} - \mathbf{D}$ in factored form. A valid bound is obtained from its solution $\mathbf{w}_0$ and the multiplier $\lambda$ of the coancestry constraint without relying on the solver's precision: $\mathbf{w}_0$ is first shifted by a constant within each sex so that its sex sums are exactly one half, which keeps $\mathbf{w} - \mathbf{w}_0$ in $V$ for every plan; the convex part is then replaced by its linearization at $\mathbf{w}_0$, which lies below it on the plans, and the Lagrangian $\boldsymbol{\mu}^\top \mathbf{w} - \lambda(\mathbf{w}^\top \mathbf{G} \mathbf{w} - 2\theta)$ then separates over animals and is maximized exactly over integer counts with the given totals by taking single matings in order of their marginal value within each sex. Minimizing over $\lambda$ gives the bound. The diagonal was taken as a fraction (0.15, 0.30 or 0.45, whichever gave the largest valid diagonal) of the conditional variance of each animal given the others, computed from $\mathbf{G}$ restricted to $V$ because $\mathbf{G}$ itself is singular, and shifted down by the smallest eigenvalue of $\mathbf{G} - \mathbf{D}$ on $V$ where that was negative; small negative eigenvalues left after clipping at zero are covered by an added term. Where $\mathbf{G}$ has an eigenvalue near zero on $V$, as on the full QTLMAS2010 set (Table S13), $\mathbf{D}$ is near zero and the bound is close to the relaxation bound; on the candidates left after removal it can be smaller. Moving part of a quadratic form to a diagonal that does not change its value on the feasible points is the device of Poljak and Wolkowicz (1995) for 0–1 quadratic programs, and the QCR method of Billionnet et al. (2009) finds the best such perturbation, also using the equality constraints, by semidefinite programming. Our diagonal is a heuristic choice and was not optimized in that sense, so a stronger bound of this kind may exist.

**Removing candidates.** In the separable maximization the effect of giving animal $k$ at least one mating can be computed in closed form; if the resulting bound is below the gain of the best plan found, no better plan uses $k$, and $k$ was removed. The first round used $\mathbf{D} = 0$ on the full candidate set; the bound was then recomputed on the remaining candidates, with $\mathbf{D}$ computed for them, until no more were removed (at most eight rounds). Integer OCS (Equation (7) of the article) was then solved on the remaining candidates with the best plan found as starting solution, for at most 20 minutes, with six or eight threads and a relative optimality tolerance of $10^{-4}$, and with the redundant constraint that the convex part plus the piecewise terms is within the budget added to strengthen the relaxations. The best plan found includes the plans of the local search and of the earlier integer solves; every plan was checked on the full candidate set. The upper bound reported in Table S13 is the smaller of the bound that uses the integer structure (column *strengthened*) and the solver's bound; the latter depends on the solver's tolerances (Section S3), so where it is the smaller one the value is good to those tolerances only.

**Results.** On the PIC line with 30 and 60 matings the bound that uses the integer structure (Table S13) was 15 to 63% smaller than the relaxation bound. At budgets of 0.015 and above it excluded all but 32 to 74 of the 691 candidates, and integer OCS on the rest reached the solver's tolerance in all 6 cases, so the best plans found were within 0.01% of gain of the optimum, to the solver's tolerance. At the three tightest budgets, where the solves stopped at the time limit, the solver's bound places the best plan found at most 5.89%, 2.32% and 1.13% of gain below the optimum at 30 matings (the relaxation bound as computed for Table S13 was 7.29%, 2.99% and 1.73%; Section 3.2 of the article reports the first as 7.28%), and 1.20%, 0.22% and 0.04% at 60. On QTLMAS2010, where $\mathbf{D}$ is near zero on the full candidate set (see above), the bound with the integer structure hardly differed from the relaxation bound on the full candidate set, but at budgets of 0.015 and above the removal still excluded all but 41 to 709 of the 3 226 candidates, and integer OCS on the remaining candidates placed the best plan at most 0.60% of gain below the optimum at 30 matings and 0.09% at 60, by the solver's bound where the solve stopped at the limit. At the three tightest budgets integer OCS was tried only at $\theta = 0.005$ with 30 matings, where it did not get beyond its first node in 20 minutes (Table S13); the other cases were not run. The bounds at 30 matings are 6.45% with the integer structure at $\theta = 0.005$, and 2.40% and 1.53% at the next two budgets, where only the relaxation bound and one round of removal were computed. Over both sets the solver improved on the best plan known before in 3 of 19 solves, by at most 0.038% of gain.

**Table S13.** Bound that uses the integer structure, with at most three matings per dam. *Kept*: candidates left after removal, of 691 on the PIC line and 3 226 on QTLMAS2010. *Mean* $d$: mean of the diagonal $\mathbf{D}$ on the kept candidates. *Relaxation* and *strengthened*: bounds above the best plan found before this step (%); the relaxation bound is recomputed here with $\mathbf{D} = 0$ and can exceed that of Table S6 in the second decimal. *Status* and *nodes*: integer OCS on the kept candidates (*solved*: relative tolerance of $10^{-4}$ reached; *limit*: stopped at 20 minutes; *not run*: only the bounds and the removal were computed). *Found*: gain added to the best plan found before this step (%). *Left*: smallest upper bound above the best plan from this step (%); for QTLMAS2010 with 30 matings at $\theta = 0.005$ the 60-minute solve of Section S3 gives 6.28%.

| Candidate set | $N$ | $\theta$ | kept | mean $d$ | relaxation | strengthened | status | nodes | found | left |
|---|---|---|---|---|---|---|---|---|---|---|
| PIC line | 30 | 0.005 | 691 | 0.084 | 7.29 | 6.22 | limit | 90 | 0.000 | 5.89 |
| | | 0.0075 | 662 | 0.088 | 2.99 | 2.52 | limit | 119 | 0.000 | 2.32 |
| | | 0.01 | 396 | 0.129 | 1.73 | 1.35 | limit | 1510 | 0.000 | 1.13 |
| | | 0.015 | 74 | 0.346 | 0.68 | 0.25 | solved | 21215 | 0.000 | 0.00 |
| | | 0.02 | 63 | 0.371 | 0.41 | 0.20 | solved | 10431 | 0.000 | 0.00 |
| | | 0.03 | 32 | 0.436 | 0.13 | 0.05 | solved | 115 | 0.000 | 0.01 |
| PIC line | 60 | 0.005 | 666 | 0.087 | 1.55 | 1.28 | limit | 104 | 0.000 | 1.20 |
| | | 0.0075 | 192 | 0.209 | 0.49 | 0.29 | limit | 4613 | 0.000 | 0.22 |
| | | 0.01 | 93 | 0.311 | 0.24 | 0.12 | limit | 32180 | 0.000 | 0.04 |
| | | 0.015 | 63 | 0.378 | 0.15 | 0.06 | solved | 33856 | 0.003 | 0.01 |
| | | 0.02 | 55 | 0.390 | 0.08 | 0.03 | solved | 2543 | 0.000 | 0.01 |
| | | 0.03 | 38 | 0.422 | 0.03 | 0.01 | solved | 15 | 0.000 | 0.01 |
| QTLMAS2010 | 30 | 0.005 | 3 226 | 0.001 | 6.49 | 6.45 | limit | 1 | 0.000 | 6.45 |
| | | 0.0075 | 3 190 | 0.001 | 2.40 | 2.40 | not run | – | – | 2.40 |
| | | 0.01 | 2 601 | 0.001 | 1.53 | 1.53 | not run | – | – | 1.53 |
| | | 0.015 | 709 | 0.014 | 0.68 | 0.65 | limit | 87 | 0.000 | 0.60 |
| | | 0.02 | 240 | 0.059 | 0.42 | 0.36 | limit | 5895 | 0.038 | 0.22 |
| | | 0.03 | 58 | 0.224 | 0.15 | 0.09 | solved | 2164 | 0.000 | 0.00 |
| QTLMAS2010 | 60 | 0.005 | 3 135 | 0.001 | 1.06 | 1.06 | not run | – | – | 1.06 |
| | | 0.0075 | 2 320 | 0.002 | 0.66 | 0.66 | not run | – | – | 0.66 |
| | | 0.01 | 1 132 | 0.006 | 0.40 | 0.40 | not run | – | – | 0.40 |
| | | 0.015 | 194 | 0.076 | 0.18 | 0.14 | limit | 4553 | 0.016 | 0.09 |
| | | 0.02 | 67 | 0.206 | 0.08 | 0.04 | solved | 17335 | 0.000 | 0.01 |
| | | 0.03 | 41 | 0.268 | 0.02 | 0.01 | solved | 7 | 0.000 | 0.01 |

### S10 The uncapped control per budget

The uncapped control was not given the limit of three matings per dam. Table S14 lists, for every budget, how far its plans exceed that limit. The most used dam received 9 to 31 of 150 matings on QTLMAS2010, 9 to 42 of 150 on the PIC line and up to 147 of 500 on the MoBPS populations, and in 17 of the 18 cases on QTLMAS2010 and the MoBPS populations the plan used fewer than the $N/3$ dams that any plan within the limit needs, so the excess was decided by the continuous solution before any rounding. These plans had 0.1 to 6% more gain than the capped pipeline on QTLMAS2010, 3.8 to 15.9% more on the PIC line and 19 to 41% more on the MoBPS populations, and in every case more than the relaxation bound allows any plan within the limit, although their group coancestry was also up to 2.8% above $\theta$. At $\theta = 0.01$ on QTLMAS2010 the most used dam had 13 matings, so the plan also exceeded limits of 5 and 10 matings per dam.

### S11 The mate-relationship model

A different joint model, which we call the *mate-relationship model*, drops the group-coancestry constraint and bounds the mean relationship of mates, Equation (3) of the article, instead: $\max \sum_{i,j} \frac{1}{2}(\mu_i + \mu_j)x_{ij}$ subject to $\bar{a} \leq \bar{c}_o$, the total and the limits per animal. It is an integer linear program and, with binary matings, one mating per animal and pedigree coancestry, it is strategy (v) of Toro and Pérez-Enciso (1990); with one mating per animal, as there, the concentration of matings on few sires described below cannot occur. We solved it for $\bar{c}_o \in \{-0.15, -0.12, -0.10, -0.07, -0.04, 0\}$ with at most three matings per dam, with the relative gap set to zero, and on QTLMAS2010 also with limits of 5 to 25 matings per sire, to a relative gap of $10^{-4}$.

It behaved differently from the budget-search pipeline and integer OCS, which have a group-coancestry budget. It is infeasible below a smallest value of the mean relationship of mates that depends on the population ($-0.060$ on `field_500`, $-0.123$ on `nucleus_500`, $-0.271$ on QTLMAS2010 and $-0.162$ on the PIC line), and without a limit per sire it concentrates the matings on few sires as its bound loosens: at $\bar{c}_o = 0$ one sire received 96% or more of the matings on every set, and the group coancestry of the parents rose to 0.12–0.13, four times the loosest budget of the other models. At a given mean relationship of mates it gave more gain and a higher group coancestry than the other two models.

**Table S14.** The uncapped control against a limit of three matings per dam. *Dams*: dams used by the plan. *Most used*: matings of the most used dam. *Over*: dams with more than three matings. *Excess*: matings above three, summed over dams. *Coancestry*: group coancestry of the plan relative to $\theta$ (%). *Gain*: gain of the plan above that of the capped pipeline at the same $\theta$ (%).

| $\theta$ | dams | most used | over | excess | coancestry | gain |
|:---|---:|---:|---:|---:|---:|---:|
| *QTLMAS2010 ($N = 150$; a plan within the limit needs at least 50 dams)* | | | | | | |
| 0.005 | 57 | 9 | 11 | 22 | +0.90 | 0.1 |
| 0.0075 | 48 | 11 | 17 | 37 | +1.76 | 1.5 |
| 0.01 | 44 | 13 | 19 | 47 | −0.16 | 1.7 |
| 0.015 | 36 | 18 | 17 | 63 | −1.08 | 3.1 |
| 0.02 | 27 | 23 | 16 | 80 | +0.67 | 4.6 |
| 0.03 | 19 | 31 | 12 | 100 | −0.62 | 6.1 |
| *`field_500` ($N = 500$; a plan within the limit needs at least 167 dams)* | | | | | | |
| 0.005 | 75 | 34 | 49 | 306 | +0.14 | 19.4 |
| 0.0075 | 53 | 48 | 42 | 351 | −0.10 | 23.9 |
| 0.01 | 44 | 60 | 34 | 377 | +0.22 | 27.3 |
| 0.015 | 29 | 84 | 25 | 416 | −0.03 | 32.3 |
| 0.02 | 23 | 106 | 17 | 438 | +0.63 | 36.0 |
| 0.03 | 12 | 147 | 10 | 466 | +0.16 | 40.8 |
| *`nucleus_500` ($N = 500$; a plan within the limit needs at least 167 dams)* | | | | | | |
| 0.005 | 54 | 34 | 35 | 357 | −0.30 | 20.5 |
| 0.0075 | 35 | 43 | 30 | 402 | +0.39 | 22.8 |
| 0.01 | 30 | 51 | 25 | 416 | −0.07 | 24.4 |
| 0.015 | 24 | 65 | 18 | 434 | +0.61 | 27.1 |
| 0.02 | 16 | 78 | 16 | 452 | −0.57 | 28.4 |
| 0.03 | 15 | 101 | 12 | 460 | −0.27 | 30.8 |
| *PIC line ($N = 150$; a plan within the limit needs at least 50 dams)* | | | | | | |
| 0.005 | 50 | 9 | 18 | 42 | +2.79 | 3.8 |
| 0.0075 | 37 | 14 | 17 | 61 | +1.89 | 6.2 |
| 0.01 | 34 | 17 | 16 | 71 | −0.56 | 7.5 |
| 0.015 | 27 | 25 | 14 | 84 | +0.40 | 10.9 |
| 0.02 | 21 | 31 | 11 | 98 | +0.41 | 12.8 |
| 0.03 | 13 | 42 | 8 | 117 | +0.12 | 15.9 |

Figure S1 places the mate-relationship model beside the budget-search pipeline and integer OCS, and Table S15 gives its plans over the grid of bounds, with at most three matings per dam and no limit per sire. The smallest attainable mean relationship of mates follows from giving each dam her least related sire and taking the $\lceil N/3 \rceil$ dams with the smallest such values; bounds below it are infeasible. On `field_500` only two bounds of the grid were feasible, so its curve joins two points. Each MoBPS structure was simulated three more times (Table S16); the smallest attainable mean relationship of mates varied by at most 0.007, and at $\bar{c}_o = 0$ every replicate placed 97% or more of the matings on one sire. Table S17 adds a limit on matings per sire on QTLMAS2010: five matings per sire at $\bar{c}_o = -0.10$ spread the matings over 32 sires and still gave a group coancestry of 0.033.

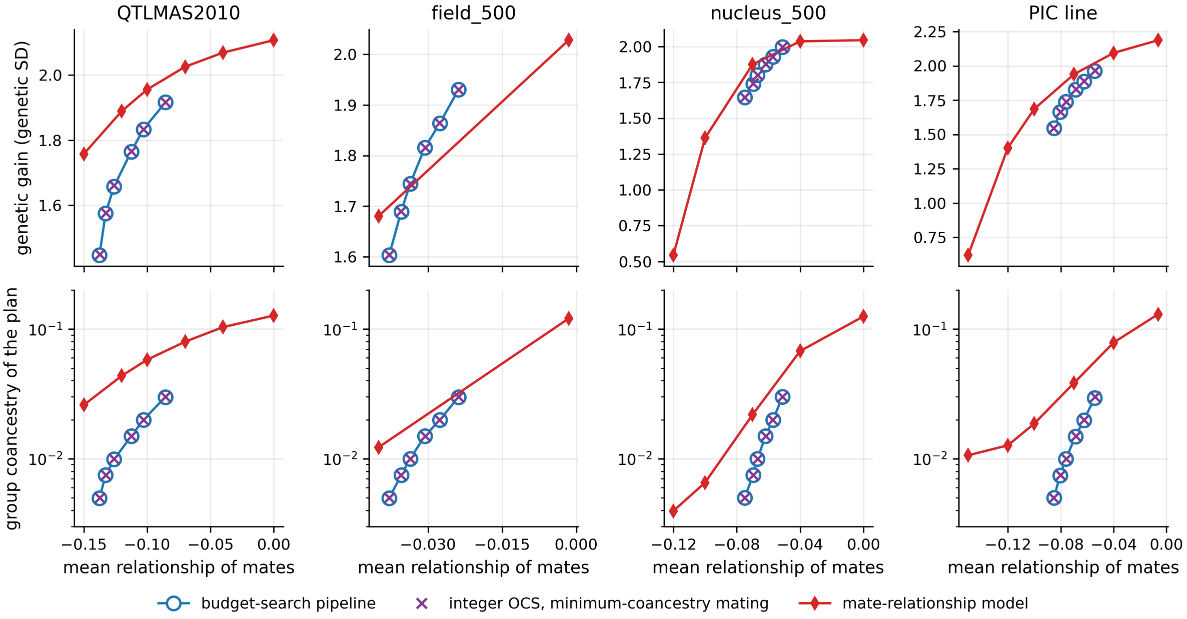


**Figure S1.** Top: genetic gain against the mean relationship of mates on the four candidate sets, with at most three matings per dam. Bottom: group coancestry of the same plans (logarithmic scale). Blue circles: budget-search pipeline at the six budgets $\theta$. Purple crosses: integer OCS at the same budgets, followed by minimum-coancestry mating; they coincide with the blue circles. Red diamonds: the mate-relationship model over its feasible bounds, with no limit on matings per sire.

#### S12 Mating design at fixed mating counts

Gain and group coancestry depend on the mating counts only (Proposition 1 of the article), so plans with the same counts can differ in the mean relationship of mates. For the counts of integer OCS at $\theta = 0.01$ on QTLMAS2010, the plan that minimizes $\sum_{i,j} G_{ij} x_{ij}$ (Equation (5) of the article) has a mean relationship of mates of $-0.126$ and the plan that maximizes it $+0.214$,

**Table S15.** The mate-relationship model over its grid of bounds $\bar{c}_o$ (at most three matings per dam, no limit per sire; solved with the relative gap set to zero). Gain in $\sigma_g$; realized mean relationship of mates $\bar{a}$; sires used; share of the matings of the most used sire; group coancestry of the plan, which the model does not bound.

| $\bar{c}_o$ | gain | $\bar{a}$ | sires | largest share | group coancestry |
| --- | --- | --- | --- | --- | --- |
| *QTLMAS2010 (smallest attainable mean relationship of mates $-0.271$)* | | | | | |
| −0.15 | 1.758 | −0.150 | 20 | 25% | 0.026 |
| −0.12 | 1.889 | −0.120 | 10 | 49% | 0.044 |
| −0.10 | 1.956 | −0.100 | 6 | 62% | 0.058 |
| −0.07 | 2.025 | −0.070 | 7 | 74% | 0.080 |
| −0.04 | 2.069 | −0.040 | 4 | 87% | 0.104 |
| 0 | 2.107 | 0.000 | 3 | 96% | 0.127 |
| *`field_500` (smallest attainable mean relationship of mates $-0.060$)* | | | | | |
| −0.15 | infeasible | | | | |
| −0.12 | infeasible | | | | |
| −0.10 | infeasible | | | | |
| −0.07 | infeasible | | | | |
| −0.04 | 1.681 | −0.040 | 39 | 20% | 0.012 |
| 0 | 2.028 | −0.002 | 1 | 100% | 0.121 |
| *`nucleus_500` (smallest attainable mean relationship of mates $-0.123$)* | | | | | |
| −0.15 | infeasible | | | | |
| −0.12 | 0.545 | −0.120 | 96 | 8% | 0.004 |
| −0.10 | 1.362 | −0.100 | 63 | 16% | 0.007 |
| −0.07 | 1.876 | −0.070 | 17 | 32% | 0.022 |
| −0.04 | 2.036 | −0.040 | 3 | 67% | 0.068 |
| 0 | 2.045 | 0.000 | 2 | 97% | 0.125 |
| *PIC line (smallest attainable mean relationship of mates $-0.162$)* | | | | | |
| −0.15 | 0.621 | −0.150 | 34 | 15% | 0.011 |
| −0.12 | 1.403 | −0.120 | 25 | 16% | 0.013 |
| −0.10 | 1.687 | −0.100 | 19 | 25% | 0.019 |
| −0.07 | 1.939 | −0.070 | 10 | 45% | 0.038 |
| −0.04 | 2.094 | −0.040 | 5 | 77% | 0.079 |
| 0 | 2.187 | −0.006 | 1 | 100% | 0.130 |

**Table S16.** Replicates of the two MoBPS structures for the mate-relationship model. *Smallest* $\bar{a}$: smallest attainable mean relationship of mates. *First feasible*: most negative feasible bound on the grid. Last two columns: sires used and share of the most used sire at $\bar{c}_o = 0$.

| Structure | seed | smallest $\bar{a}$ | first feasible | sires | largest share |
| --- | --- | --- | --- | --- | --- |
| `field_500` | 42 | −0.060 | −0.04 | 1 | 100% |
| `field_500` | 7 | −0.061 | −0.04 | 1 | 100% |
| `field_500` | 101 | −0.060 | −0.04 | 1 | 100% |
| `field_500` | 202 | −0.060 | −0.04 | 2 | 99% |
| `nucleus_500` | 42 | −0.123 | −0.12 | 2 | 97% |
| `nucleus_500` | 7 | −0.116 | −0.10 | 1 | 100% |
| `nucleus_500` | 101 | −0.120 | −0.12 | 1 | 100% |
| `nucleus_500` | 202 | −0.121 | −0.12 | 1 | 100% |

**Table S17.** The mate-relationship model on QTLMAS2010 at $\bar{c}_o = -0.10$ with a limit on matings per sire, solved over all pairs to a relative gap of $10^{-4}$, and the capped pipeline at $\theta = 0.01$ for reference. Gain in $\sigma_g$; last column: gain relative to the capped pipeline.

| Model | limit per sire | gain | sires | group coancestry | difference |
| --- | ---: | ---: | ---: | ---: | ---: |
| Capped pipeline, $\theta = 0.01$ | none | 1.665 | 27 | 0.010 | |
| Mate-relationship model | 5 | 1.780 | 32 | 0.033 | +6.9% |
| Mate-relationship model | 10 | 1.857 | 18 | 0.036 | +11.5% |
| Mate-relationship model | 15 | 1.893 | 12 | 0.042 | +13.6% |
| Mate-relationship model | 25 | 1.922 | 10 | 0.041 | +15.4% |
| Mate-relationship model | none | 1.955 | 6 | 0.058 | +17.4% |

at identical gain and group coancestry. Over the six budgets the difference between the largest and the smallest mean relationship of mates was 0.26 to 0.37, larger than the spread of the mean relationship of mates of the budget-search pipeline over all budgets on this set. A solver given the model in the mating variables (Equation (6) of the article) returns one of these plans with no preference among them, so a joint model with only the group-coancestry constraint should be followed by minimum-coancestry mating or another explicit choice of design.
